# *Fusobacterium* is associated with favourable survival in head and neck cancer and mediates tumour cytotoxicity through butyrate production

**DOI:** 10.64898/2026.12.10.772826

**Authors:** Anjali Chander, Huile Lim, Armando Giuseppe Licata, James Griffiths, Aize Pellón, Amy Coulson, Xiaoping Yang, Steven Lynham, Adrien Le Guennec, Victoria Butterworth, Cynthia Sears, Gilad Bachrach, Anita Grigoriadis, John Maher, Teresa Guerrero Urbano, Mary Lei, Imran Petkar, Anthony Kong, Ifigenia Vasiliadou, Joseph Aduse-Opoku, Julian Naglik, Marzia Franceschini, Nicola Alessandro Iacovelli, Marica Zoppi, Loris De Cecco, Tiziana Rancati, David Moyes, Jacopo Iacovacci, Miguel Reis Ferreira

**Affiliations:** King’s College London (London, United Kingdom); Guys and St Thomas’ NHS Foundation Trust (London, United Kingdom); Fondazione IRCCS Istituto Nazionale dei Tumori (Milan, Italy); Basque Research and Technology Alliance (Derio, Spain); Johns Hopkins University School of Medicine (Baltimore, MD, USA); The Hebrew University-Hadassah School of Dental Medicine (Jerusalem, Israel)

**Keywords:** *Fusobacterium*, Head and neck cancer, Butyrate, Tumour microbiome, Short-chain fatty acids, Apoptosis, Radiotherapy, Cancer prognosis, Translational research

## Abstract

**Background:** Head and neck cancers (HNCs) are aggressive, with poor survival. We explored the relevance and potential mechanism of *Fusobacterium* in defining HNC prognosis.

**Results:** Patient data from The Cancer Microbiome Atlas (TCMA; N=157) and the independent MicroLearner HNC cohort (N=176) were analysed. Detectable or higher *Fusobacterium* abundance was associated with better survival outcomes in two independent HNC cohorts, whereas no similar associations were observed in colorectal cancer (CRC). In cell cultures and patient-derived organoids, the *Fn* secretome induced robust HNC cytotoxicity, with butyrate identified as the dominant effector. *Fn* and purified butyrate induced cell cycle arrest, metabolic stress and intrinsic apoptosis via similar pathways, attenuated in a butyrate-deficient *Fn* strain and, separately, by irradiation-induced suppression of butyrate production. *Fusobacterium*-related butyrate biosynthesis pathway abundance was enriched in patients with higher salivary *Fusobacterium* abundance. Human tumours with higher *Fusobacterium* abundance or greater inferred community-wide butyrate biosynthetic potential displayed transcriptional features concordant with biological processes observed *in vitro*.

**Conclusions:** *Fusobacterium* is associated with favourable survival in HNC and promotes tumour apoptosis through catabolic butyrate production with potential impact in human HN-SCC behaviour.

## BACKGROUND

Head and neck squamous cell carcinoma (HN-SCC) is a devastating disease. Tumours are often not diagnosed until advanced stages. When curable, patients with advanced (stage III-IV) HN-SCC receive either primary surgery followed by adjuvant radiotherapy or chemoradiotherapy, or primary radiotherapy or chemoradiotherapy. Despite aggressive and morbid treatment, 5-year survival rates remain poor at 28-67%.[1]

The human microbiome has an integral role within cancer biology, influencing processes such as oncogenesis and treatment response.[2] *Fusobacterium* is a genus of commensal gram-negative anaerobic bacteria found in the oral cavity, which has attracted significant interest by the oncology community. In colorectal cancer (CRC), *F. nucleatum* (*Fn*) is frequently associated with oncoprogressive effects and poor prognosis.[3,4] Mechanistically, it has been demonstrated to cause immune evasion, promotion of tumour cell proliferation and chemoresistance.[5–8] In contrast, emerging evidence suggests that *Fn* may also exert oncosuppressive effects.[9]

We previously demonstrated that increased intra-tumoural and salivary abundance of *Fusobacterium* was significantly associated with improved survival outcomes in patients with head and neck cancer (HNC). Similar observations were also reported in distinct cohorts.[10–12] Furthermore, our preliminary *in vitro* experiments showed that *Fn* causes HNC cytotoxicity, suggesting a potential tumour-suppressive role.[13]

*Fusobacterium* species nomenclature remains under discussion.[14] Throughout this manuscript, we use *Fusobacterium* to refer to genus-level associations in microbiome datasets, whereas species- and strain-level names are used where bacterial isolates were defined.

Here, we investigated a potential oncosuppressive effect of *Fusobacterium* in HNC and its underpinning molecular mechanism. Importantly, we show that these effects are clinically relevant and supported by human data. Our results suggest that these bacteria display context-dependent effects with potential therapeutic value.

## MATERIALS AND METHODS

### The Cancer Microbiome Atlas (TCMA) data source and processing

Microbiome data (genus and species levels relative abundance tables) of HNC and colorectal (CRC) patients were obtained from the TCMA database (https://tcma.pratt.duke.edu, last accessed August 2025).[15]

Metadata, including curated survival data, was obtained through the UCSC cancer genome browser ((https://tcga.xenahubs.net). Overall survival (OS) was assessed.

Whole-genome sequencing–derived microbial data were accessed from a publicly available TCGA microbial content resource reported by Ge *et al*, which provides species-level bacterial read counts and sequencing alignment metrics.[16] Multivariate Cox proportional hazards regression adjusted for potential confounders; full details are provided in the supplementary methods.

### MicroLearner study

The MicroLearner observational study of the microbiome in patients treated with radiotherapy for head and neck cancers was registered on ClinicalTrials.gov (ID: NCT03294122) and approved by the local Ethical Committee (ID INT 11/17). All patients provided written informed consent and agreed that incidental findings would not be disclosed to them or any clinician. Analyses reported herein were exploratory and aimed to investigate whether associations between *Fusobacterium* abundance and clinical outcomes were directionally concordant with those observed in TCMA, rather than to establish or validate a prognostic abundance threshold. Further details are provided in supplementary methods. Treatment, sampling and processing details are provided in supplementary methods.

### Genomic analysis of bacterial butyrate production pathways

Whole-genome sequences of bacterial type strains as described were obtained from public repositories and annotated using Prokka (v1.15.6) and BLASTp (v2.16.0) as defined in supplementary methods.

In MicroLearner, microbial functional pathway abundance was inferred from shotgun metagenomic data, and *Fusobacterium*-contributed butyrate biosynthesis pathway abundance was compared between patients with high and low salivary *Fusobacterium* RA.

### Preparation of bacterial cultures and supernatant

Preparation of bacterial cultures and supernatant followed previously published principles.[13] Further details are provided in supplementary methods.

### Metabolomics analysis

Samples were analysed with Nuclear Magnetic Resonance (NMR) spectroscopy. Sample preparation and data acquisition are detailed in supplementary methods.

### Cell culture and assays

#### 2D HNC cell line culture and harvesting

Adherent HNC cell lines were maintained in the following media: TR146 cells were cultured in Dulbecco’s Modified Eagle Medium (DMEM) supplemented with 10% foetal bovine serum (FBS) and 1% penicillin-streptomycin. HSC3 and HN5 cells were cultured in high-glucose DMEM containing L-glutamine and 1 mM sodium pyruvate, supplemented with 10% FBS and 1% penicillin-streptomycin. Cells were cultured in a humidified incubator at 37°C with 5% CO_2_ and 95% relative humidity. For harvesting, the culture medium was aspirated and cells were washed once with pre-warmed (37°C) phosphate buffered saline (PBS) solution. Cells were detached using 0.25% trypsin, incubated for 10-15 minutes under the aforementioned culture conditions and neutralised with DMEM. Cell suspensions were centrifuged at 400 x g for 5 minutes. Pellets were washed twice and resuspended with Roswell Park Memorial Institute (RPMI) medium and resuspended in RPMI supplemented with 20% FBS, 1% l-glutamine and 1% HEPES. Cells were counted and seeded as required.

#### 2D and 3D co-culture experiments

<u>2D co-cultures:</u> a total 5 x 10^4^ cancer cells were seeded into 48-well plates and cultured as previously described.[13] Cells were incubated for 24 hours prior to bacterial inoculation. Prior to bacterial inoculation, the culture medium was replaced with antibiotic-free medium.

<u>3D co-cultures:</u> organoids were harvested 48-72 hours in advance, digested, washed and resuspended in Cultrex. One 15µl dome was plated per well in pre-warmed 48-well plates. Plates were incubated for 30-60 minutes at 37°C to allow matrix solidification, after which 300µl of pre-warmed complete organoid medium was added to each well. Organoids were maintained at 37°C in 5% CO_2_ and 95% relative humidity until ready for experimental use or passaging.

<u>Bacterial inoculation:</u> *Fn* was prepared as outlined in *‘‘Preparation of bacterial cultures and supernatant*’. Bacterial optical density was measured spectrophotometrically at 600nm. Based on a previously established growth curve, the appropriate volume of bacterial suspension was calculated according to the desired multiplicity of infection (MOI) and added to the co-cultures. Plates were then returned to the incubator for continued culture.

Supernatant inoculation: defined volumes of the sterile-filtered *Fn* supernatant were added to co-culture media in defined volumes.

<u>Short-chain fatty acid (SCFA) supplementation:</u> SCFA solutions were prepared to match the concentrations of the predominant SCFAs quantified in *Fn* supernatant via NMR spectroscopy. Sodium butyrate (33.47mM), sodium formate (11.2mM) and sodium propionate (2-4mM) were dissolved in RPMI supplemented with 20% FBS (to match the co-culture medium). SCFA concentrations were based on metabolomics data and compound molecular weights. Solutions were sterile-filtered (0.2µm) and added in equivalent volumes to match *Fn* supernatant conditions.

#### Cell viability assay

Two-dimensional HNC cell line viability was assessed using the CellTiter-Glo 2.0® reagent (Promega) according to manufacturer instructions. Details are given in supplementary methods.

#### Crystal violet cell staining

After air-drying, cells were stained with 1% (w/v) crystal violet solution for 20 minutes, before washing twice. 33% acetic acid was subsequently added in order to solubilise the bound dye. A 100µl aliquot of the solubilised dye was transferred to a 96-well plate for absorbance measurement at 620nm.

#### Readout timing and statistical analysis

Unless otherwise specified, cell viability endpoints were measured at 3–5 days post-stimulus, based on prior optimisation indicating a lag phase in radiotherapy- and microbe-induced effects.[13,17]

All experiments were performed with 3-5 biological replicates as indicated in the text. Where applicable, paired t-tests were used to compare conditions. A *P* value ≤0.05 was considered statistically significant.

#### Flow cytometry

HNC cells were exposed for 18 hours to either *Fn* supernatant or sodium butyrate, alongside untreated controls, and then assessed for cell death using Annexin V-FITC and propidium iodide staining. Flow cytometry was used to distinguish viable, early apoptotic, late apoptotic/secondary necrotic and necrotic cells. Further details are given in supplementary methods.

#### Proteomics

TR146 HNC cells were treated with Fn supernatant or sodium butyrate, alongside untreated controls, before proteins were extracted and prepared for label-free proteomic analysis by LC-MS/MS. Differentially expressed proteins were identified and analysed using Reactome pathway enrichment approaches. Complementary pathway enrichment analyses were performed in matched TCGA/TCMA datasets using continuous regression models, as detailed in supplementary methods. Community phenotype indices (CPIs) were calculated as relative abundance-weighted estimates of microbial metabolite biosynthetic potential, using genus-level metabolic phenotypes derived from previously reported genomic reconstruction.[18] CPI values were normalised to the cumulative relative abundance of genera represented in the reference database.

### Cell irradiation

HNC cells, Fn suspensions and epithelial/bacterial co-cultures were irradiated using a clinical linear accelerator, with each experimental set-up planned on CT and modelled in the treatment planning system to ensure homogeneous dose delivery. Irradiation was delivered using 6 MV photons, with monitor units calculated and independently verified, and irradiated bacteria or bacterial supernatants were then used immediately or after culture for downstream co-culture, viability and metabolomic analyses; further details are given in supplementary methods.

### Statistical considerations

All analyses were conducted in R v4.5.1.[19]

Given the exploratory nature of clinical analyses, interpretation was based on the direction, magnitude and precision of effect estimates, their concordance across cohorts and their robustness to clinical adjustment, rather than solely on conventional thresholds of statistical significance.[20]

Time-to-event outcomes (e.g. survival) were evaluated using Kaplan–Meier estimates, log-rank tests and Cox proportional hazards models unless otherwise specified. Correlations were assessed using Spearman’s rank correlation. *In vitro* experiments were analysed using paired two-tailed t-tests or Wilcoxon rank-sum where appropriate. False discovery rate correction was applied as specified in the text. Unless otherwise stated, statistical significance was defined as p ≤ 0.05.

## RESULTS

### *Fusobacterium* is associated with better survival in two independent HNC cohorts

We previously showed that, among bacterial genera detected in HNC tumours, *Fusobacterium* detectability was uniquely associated with better survival outcomes.[13] This association remained independent of established clinical prognostic factors including human papilloma virus (HPV) status, disease stage and smoking status.[13] Because the cancer microbiome atlas (TCMA) HNSC dataset (N=157) has been updated with a new decontamination algorithm since our previous publication, we performed an updated analysis (demographics: supplementary table 1). We confirmed that patients with detectable *Fusobacterium* had better overall survival (OS; P=0.002; figure 1A). In contrast, in TCMA patients with colorectal cancer (CRC; N=162; demographics: supplementary table 2), we did not find statistically significant associations between *Fusobacterium* detectability and OS (*P*=0.3; figure 1B).

**Figure 1.**
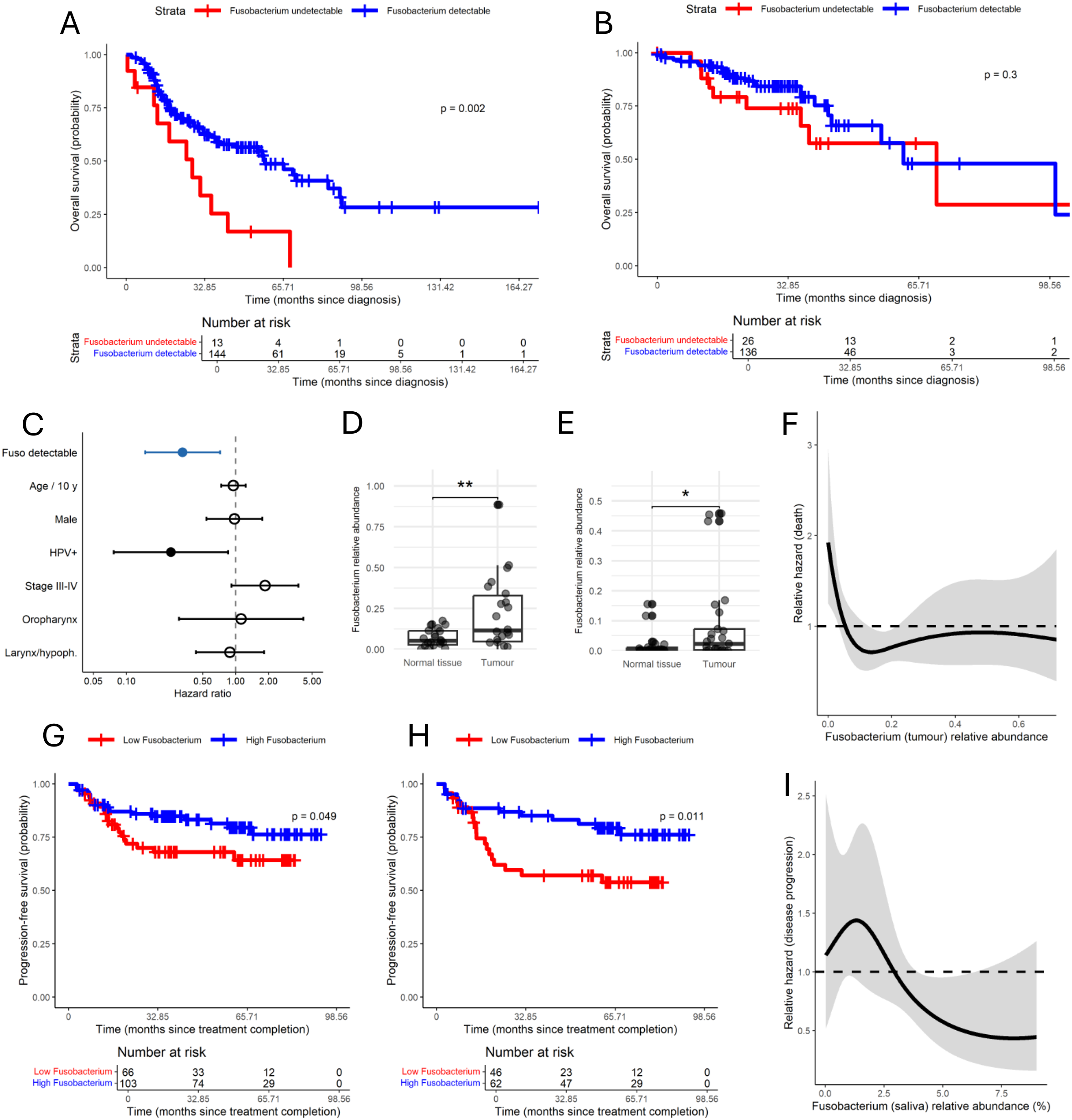
*Fusobacterium* is associated with improved survival in HNC with a non-monotonic abundance-outcome relationship. **(A)** Kaplan–Meier analysis of overall survival (OS) in the TCMA head and neck cancer (HNSC) cohort (N = 157) stratified by *Fusobacterium* detectability shows that patients with detectable *Fusobacterium* had improved OS. **(B)** Kaplan–Meier OS analysis in the comparator TCMA colorectal cancer (CRC) cohort (N = 162), showed no significant association between *Fusobacterium* detectability and survival. **(C)** Multivariable Cox proportional hazards model of OS in HNSC patients with complete clinical data (N=140), incorporating *Fusobacterium* detectability, age, sex, HPV status, clinical disease stage and anatomical subsite. Horizontal lines represent 95% confidence intervals; filled circles indicate P<0.05. **(D–E)** *Fusobacterium* relative abundance (RA) in matched normal and tumour tissue in HNSC (D) and CRC (E), showing that in both tumour types, *Fusobacterium* RA was significantly higher in tumour compared to normal tissue. **(F)** Restricted cubic spline Cox model of OS in HNSC demonstrated a non-linear association between intra-tumoural *Fusobacterium* RA and hazard of death. The relative hazard (RH) was highest at low RA and decreased at low-to-intermediate levels, with no additional survival benefit at higher abundance. The dashed line indicates RH=1. **(G)** Kaplan–Meier analysis of progression-free survival (PFS) in the independent MicroLearner cohort (N = 169), stratified by salivary *Fusobacterium* RA using an exploratory ROC-derived threshold. A trend toward improved PFS was observed in the FusoHI group. **(H)** PFS analysis restricted to MicroLearner patients excluding HPV-positive oropharyngeal cancers (N = 108) demonstrated significantly improved PFS in the FusoHI group. **(I)** Restricted cubic spline Cox model in MicroLearner patients excluding HPV-positive oropharyngeal cancers showed a trend toward a non-linear association between salivary *Fusobacterium* RA and hazard of progression, with highest hazard at low abundance. The dashed line indicates RH=1.

In HNC, the association between *Fusobacterium* detectability and OS remained significant after adjusting for age, sex, HPV status, clinical disease stage and anatomical subsite (HR=0.33, 95% CI 0.15–0.72, P=0.006; Figure 1C). Results were largely unchanged in sensitivity analyses accounting for tumour necrosis, cellularity, cumulative smoking exposure, non-proportional hazards for HPV status and potential small-sample estimation bias. Stratification by tissue source site attenuated the association, however, it remained directionally concordant (HR=0.44, 95% CI 0.18– 1.08, P=0.073; supplementary table 3).

HNC patients had significantly higher *Fusobacterium* relative abundance (RA; mean/standard deviation: 18%/19% vs. 10%/18%) than CRC patients (P<0.001) and in both HNC and CRC *Fusobacterium* was more abundant in tumour than in matched normal tissue (figures 1D/E).

Microbial effects may be non-linear, so we next investigated the relationship between Fusobacterium RA and OS using cubic splines. A significant non-linear association with OS was observed (P=0.041 for non-linearity). The relative hazard of death was highest at very low Fusobacterium RA and decreased sharply with increasing abundance, with no clear additional survival benefit at higher abundances (Figure 1F). Among patients with detectable *Fusobacterium*, increasing RA was not significantly associated with OS (P=0.51), consistent with a threshold-like association.

To investigate whether the association between *Fusobacterium* abundance and clinical outcome observed in TCMA could also be detected using salivary measures, we explored data from the prospective MicroLearner study (N=176), excluding patients with salivary and lacrimal gland malignancies but retaining all mucosal HNCs (N=169; demographics: supplementary table 4). As no deaths occurred during follow-up, we used progression-free survival (PFS) rather than OS. Because all patients had detectable *Fusobacterium* in their saliva, we used an exploratory ROC-derived threshold of 1.988%, calculated using progression status in the full cohort, to separate patients with high (Fuso-HI) versus low (Fuso-LO) relative abundance (RA) of *Fusobacterium*. Higher salivary *Fusobacterium* RA was associated with improved PFS (HR=0.54, 95% CI 0.29–1.01; log-rank P=0.049; Figure 1G). We observed a substantially lower proportion of progression events in HPV-positive oropharyngeal cancer patients (7/61; 11.5%) compared with the remaining cohort (32/108; 29.6%), limiting statistical power. We thus performed an exploratory subgroup analysis excluding HPV-positive oropharyngeal cancers, where we observed a more pronounced association (N=108; HR=0.41, 95% CI 0.20–0.84; log-rank P=0.011; Figure 1H). Similarly to the TCMA cohort, cubic spline analysis in this population suggested a non-linear relationship between *Fusobacterium* RA and PFS (P=0.033 for non-linearity; P=0.075 for the overall association), with a reduction in the estimated relative hazard with increasing abundance beyond approximately 1.5% (Figure 1I). Whilst the overall spline shapes differed between tumour (TCMA) and saliva (MicroLearner) samples, both cohorts showed a concordant reduction in estimated hazard over a range of lower-to-intermediate *Fusobacterium* RA. To further investigate the robustness of these observations, we performed sensitivity analyses (supplementary table 5). Adjustment for anatomical subsite and oropharyngeal HPV status only modestly attenuated the associations in the overall and restricted cohorts (adjusted HR=0.58, 95% CI 0.31–1.10, P=0.094 and HR=0.43, 95% CI 0.21–0.88, P=0.021, respectively). Evidence of non-linearity in the restricted cohort persisted after clinical adjustment (P=0.047 for non-linearity). Given the biological heterogeneity of mucosal HNCs, we also investigated whether the association differed between nasopharyngeal cancers (NPCs) and other HNCs. Within the restricted cohort, favourable point estimates were observed in both NPC (HR=0.29, 95% CI 0.09–0.88) and non-NPC patients (HR=0.59, 95% CI 0.24–1.47), with no statistically significant evidence of interaction (P=0.389).

Together, these findings suggest that the presence of *Fusobacterium* in the HNC environment is associated with improved survival outcomes, with a non-monotonic, threshold-like relationship in which higher abundance does not confer additional benefit.

### *Fusobacterium* causes HNC cytotoxicity, which interacts with radiotherapy-mediated killing

We previously reported that *Fusobacterium nucleatum* (*Fn*) caused HNC cytotoxicity across different HNC cell lines (TR146, HSC3, HN5) at multiplicities of infection (MOIs) ranging 0.5-100, assessed using ATP-based viability, lactate dehydrogenase and crystal violet assays performed 48-72h post-inoculation (figure 2A-B and supplementary figures S2-3).[13] When inoculated live into co-cultures with mammalian cells (i.e., in the presence of oxygen), Fn remained viable for up to 36 h, although viability decreased over time. We also showed that similar effects were observed with two different wildtype *F. nucleatum* subsp. *nucleatum* (Fnn) strains (ATCC 23726 and 25586) and with another *Fusobacterium* species (*Fusobacterium periodonticum* (*Fper*)), but not with *Prevotella oralis* (*Poralis*).[13] Both *Fn* culture filtrate/supernatant and transwell co-culture were sufficient to cause HNC cell killing, implicating soluble mediators rather than surface-bound molecules.[13] These findings provided the rationale for the present study.

**Figure 2.**
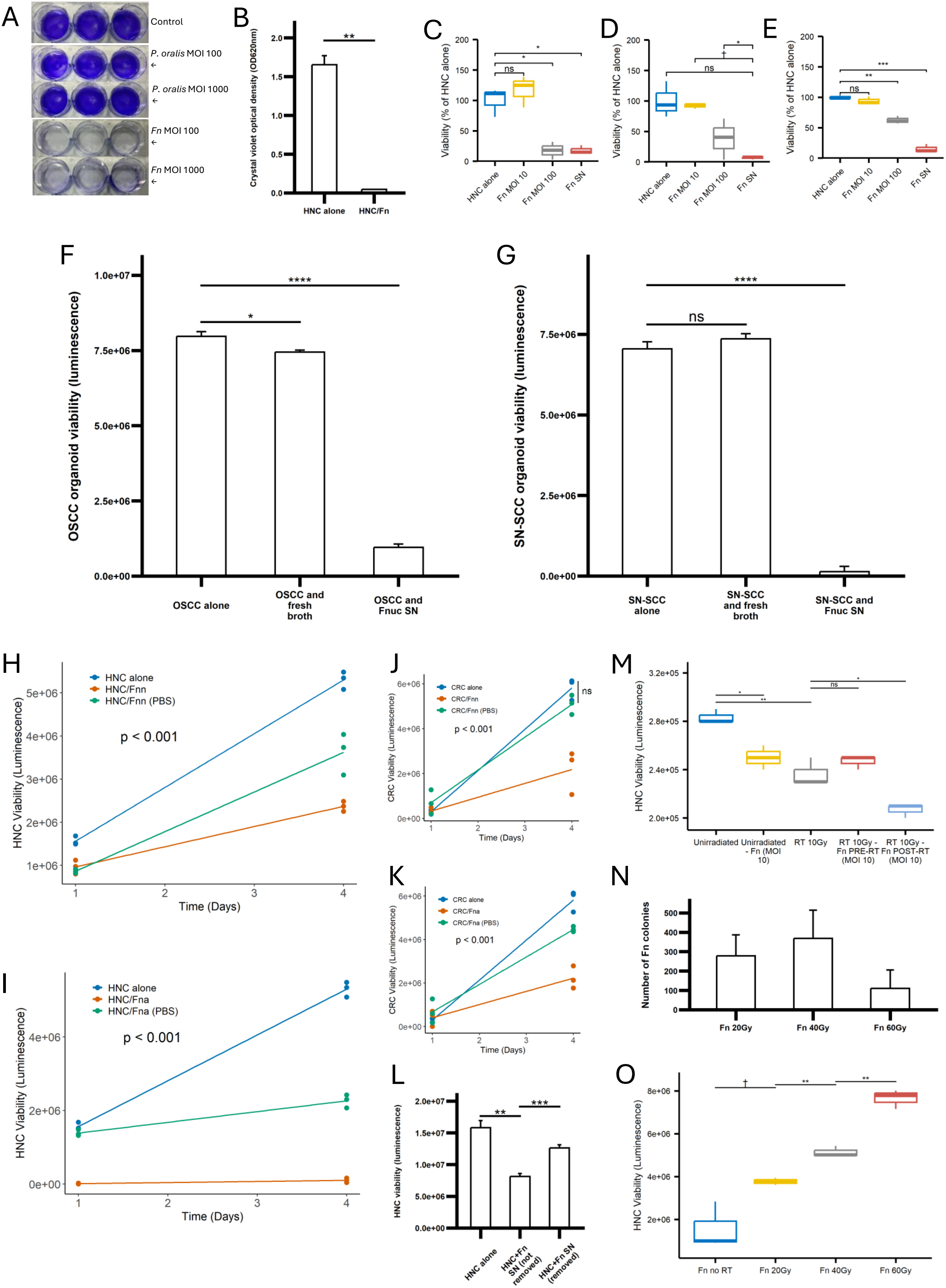
*Fusobacterium nucleatum* induces HNC cytotoxicity via secreted factors and interacts with radiotherapy-mediated killing. **(A–B)** Representative crystal violet staining (A) and quantification (B) demonstrating reduced HNC viability of cells following exposure to *Fn* but not with *P. oralis* (see also supplementary figures S2-S3). **(C–E)** HNC cells were cultured in 0% (C), 10% (D) and 20% (E) FBS and exposed to PBS-washed live *Fn* (MOI 10 or 100) or *Fn* supernatant (Fn SN). *Fn* reduced viability across conditions. **(F–G)** Validation in patient-derived organoids from oral squamous cell carcinoma (OSCC; F) and sinonasal squamous cell carcinoma (SN-SCC; G). Fn SN reduced organoid viability. **(H–I)** HNC cells were exposed to live *F. nucleatum* subsp*. nucleatum* (Fnn) inoculated within its supernatant or following PBS washing and assessed at 24 and 96 hours. *Fn* exposure suppressed tumour cell expansion over time. Similar effects were observed with *F. nucleatum subsp. animalis* (Fna). P values indicate the significance of the Time × Condition interaction in linear regression (i.e., whether trends over time differ between conditions). (**J–K**) Parallel experiments performed in CRC (HT29) cells showed attenuated growth suppression compared with HNC, suggesting tumour-type specificity. **(L)** Removal of Fn SN after 24h partially restored HNC viability at 96h. **(M)** HNC cells were irradiated (10Gy) with or without PBS-washed *Fn* (MOI 10) added before or after irradiation. Additive killing was observed when *Fn* was introduced post- but not pre-radiotherapy. **(N)** *Fn* cultures exposed to 20–60 Gy remained viable, indicating resistance to irradiation. **(O)** *Fn* irradiated prior to HNC cell infection induced progressively less cytotoxicity, suggesting that radiotherapy reduces production and/or activity of the secreted factor(s) mediating HNC killing. Significance levels: ns: not significant; †: p<0.1; *: p<0.05; **: p<0.01; ***: p<0.001; ****: p<0.0001. Abbreviations: MOI, multiplicity of infection; SN, supernatant; BHI, brain heart infusion medium.

To optimise our model to observe the effects of longer-term bacterial exposure, we tested whether *Fn*-mediated cytotoxicity varied across foetal bovine serum (FBS) supplementation conditions. Across 0–20% FBS, *Fn* reduced HNC viability with broadly similar magnitude, while *Fn* cell-free supernatant consistently caused the greatest cytotoxic effect compared with PBS-washed live bacteria (figure 2C-E), suggesting that *Fusobacterium*-mediated cytotoxicity is robust across nutrient- and growth factor-poor to -rich conditions. To test whether *Fusobacterium*-mediated HNC killing was valid in more physiologically-relevant models, we counter-validated our observations using patient-derived organoids of oral squamous cell carcinoma (SCC) and sinonasal SCC, where sterile-filtered Fn SN caused a substantial and significant reduction in organoid viability, with comparatively minor effects observed with fresh medium (uninoculated brain heart infusion (BHI) medium; figure 2F-G).

To further characterise the temporal dynamics of *Fusobacterium*-mediated cytotoxicity, we next examined the effect of *Fn* exposure on tumour cell viability over time. HNC cells were exposed to live Fn inoculated within its culture supernatant or following PBS washing, with expansion assessed at 24 and 96 hours post-exposure using an ATP-based viability assay. Across conditions, *Fn* exposure consistently caused growth suppression, more so when inoculated within its supernatant (figure 2H). Given recent observations that *F. nucleatum* subsp*. animalis* clade 2 (*Fna2*) is selectively enriched in CRC, we performed the same experiment with this subspecies and found that it analogously reduced HNC expansion (figure 2I).[14,21] To further examine potential tumour site and/or type-specific effects, we then performed the same experiments using a CRC cell line (HT29) and we observed that growth suppression was less marked in CRC cells, particularly with *Fnn* washed in PBS, where dynamic changes in viability were not different from control (figures 2J-K). Removal of *Fn* SN after 24 hours partially reversed HNC cell line (TR146) cytotoxicity, highlighting the importance of exposure duration in shaping the observed phenotype (figure 2L). Together, these findings implicate the *Fn* secretome as a key mediator of HNC cell cytotoxicity.

We reasoned that *Fusobacterium* may modulate HNC response to radiotherapy, which is a primary or adjuvant modality in curative HNC treatment. We thus developed an irradiation model where 2D cell cultures of HNC were exposed to megavoltage photon radiotherapy (10Gy in a single fraction) in a clinically-active linear accelerator either in isolation, or with the addition of PBS-washed *Fn* (MOI 10) either before or after irradiation. We found that *Fn* caused additive killing when added to HNC cultures after, but not before radiotherapy (figure 2M). To further ascertain whether this effect was due to radiotherapy-induced *Fusobacterium* killing, we irradiated *Fn* cultures with radiation doses ranging 20-60Gy in single fractions and noticed that *Fn* remained viable as it formed new colonies after replating, indicating that Fn can survive exposure to high-dose irradiation (figure 2N). However, after irradiation, *Fn* caused progressively less killing of HNC, consistent with reduced production or activity of the secreted factor(s) mediating HNC killing (figure 2O), which we investigated further below.

### *Fusobacterium* mediates HNC killing primarily via catabolic butyrate production and inferred salivary butyrate biosynthesis potential differs between patients stratified by Fusobacterium RA

We next sought to identify the nature of the responsible secreted factor(s). Firstly, to assess whether proteinaceous compounds mediated HNC killing, *Fn* SN or uninoculated (fresh) medium was treated with proteinase K to enzymatically degrade secreted proteins and subsequently heated to inactivate the proteinase K. HNC cells were then exposed to either untreated or proteinase K-treated *Fn* SN and cell viability was then assessed. As a control, uninoculated BHI medium was similarly subjected to proteinase K treatment, heat-inactivated to neutralise enzymatic activity and added to HNC cultures. Neither proteinase K treatment nor heat inactivation of BHI compromised *Fusobacterium* secretome-mediated HNC killing, consistent with a non-proteinaceous mediator (Figure 3A). A proteinase K-associated slight reduction in viability may reflect proteinase K-induced FBS degradation within the inoculated culture medium.

**Figure 3.**
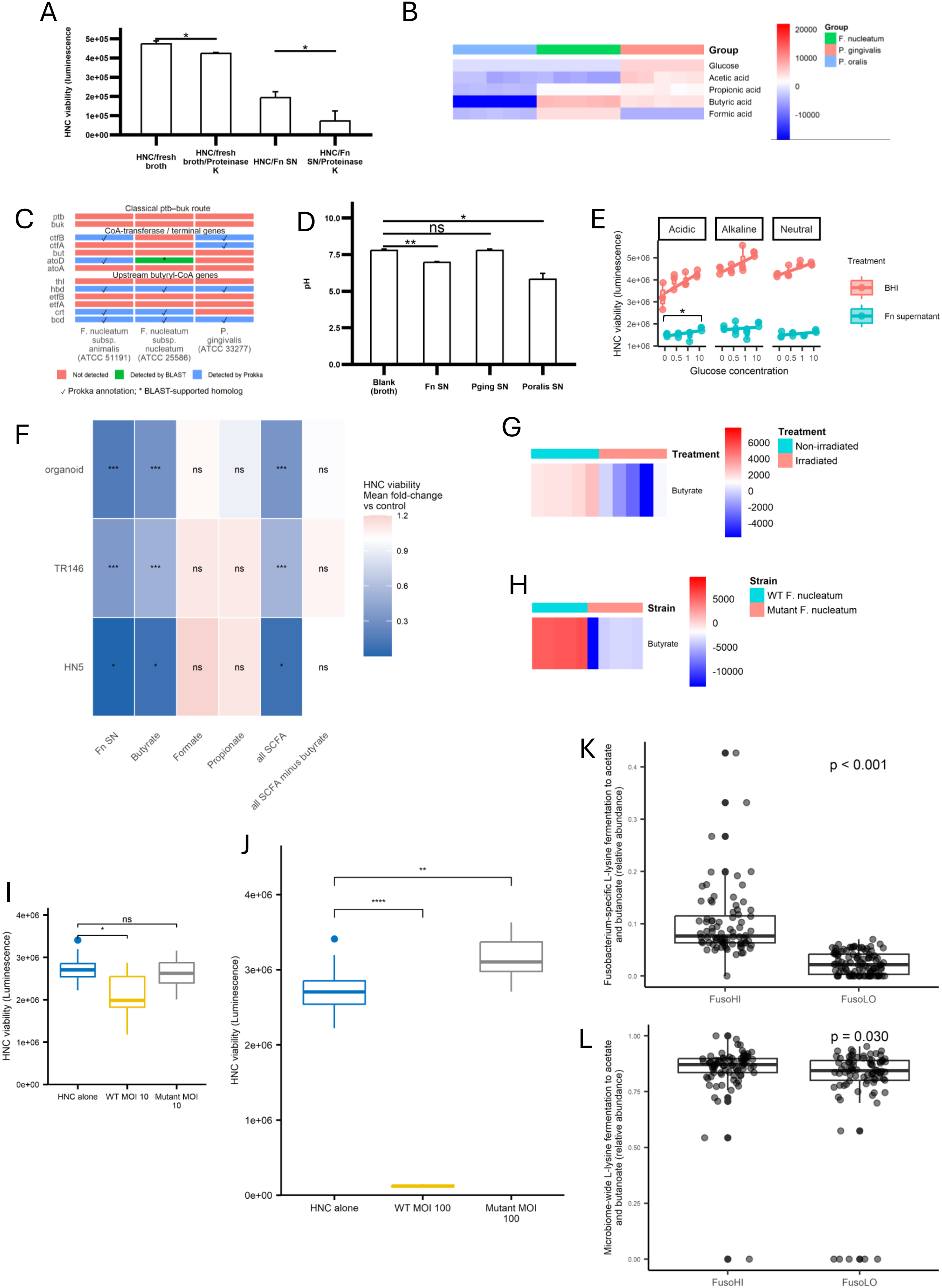
*Fusobacterium* kills HNC mainly via butyrate and inferred salivary butyrate biosynthesis differs by *Fusobacterium* RA. (A) HNC cell viability following exposure to untreated or proteinase K–treated *Fn* SN or control BHI medium. Proteinase K treatment and heat inactivation did not abrogate Fn SN–mediated cytotoxicity, indicating a non-proteinaceous mediator. (B) Untargeted NMR metabolomic profiling of bacterial supernatants from *Fn* and comparator oral bacteria. *Fn* showed comparatively higher butyrate production. (C) Genomic comparison of lysine-associated butyrate biosynthesis genes across *Fn* subspecies and *P. gingivalis*, showing conservation of the CoA-transferase–associated pathway in *Fn* and partial absence in *P. gingivalis.* (D) Measurement of supernatant pH demonstrated modest acidification by *Fn* and greater acidification by *P. oralis*, indicating that extracellular acidification alone does not explain HNC cytotoxicity. (E) Glucose consumption and supplementation experiments demonstrate that *Fn*-mediated HNC killing counteracts the oncoprogressive effect of glucose supplementation. Although extracellular glucose availability partially modulated cytotoxicity under acidic conditions, Fn SN remained significantly cytotoxic relative to glucose-matched controls. (F) Effects of secreted metabolites on the viability of HNC cell lines and a HNC patient-derived organoid (oral SCC). Butyrate alone recapitulated *Fn* SN-mediated cytotoxicity, whereas formate and propionate did not. (G) NMR quantification of bacterial supernatant following 10Gy irradiation demonstrating reduced butyrate concentrations, implicating radiation-induced reduction of butyrate output in attenuated cytotoxicity. (H) NMR metabolomic profiling comparing wildtype Fn with a butyrate-pathway mutant (FN0271) demonstrated reduced butyrate production in the mutant strain. (I-J) HNC viability following exposure to wildtype or mutant *Fn* at MOI 10 (I) or 100 (J), showing attenuation of cytotoxicity with reduced butyrate production. (K-L) Enrichment of the L-lysine fermentation to acetate and butanoate (butyrate) pathway in FusoHI compared with FusoLO patients in the MicroLearner cohort, shown as *Fusobacterium*-specific pathway contribution (K) and microbiome-wide pathway abundance following community normalisation (L).

To elucidate the mediators of *Fusobacterium*-induced HNC killing, we next performed untargeted metabolomic profiling using NMR spectroscopy to characterise the bacterial secretome. Metabolite profiles (Figure 3B, full profiles: supplementary figure S4) were generated for *Fn*, which causes HNC killing, and *Porphyromonas gingivalis (Pging)*/*Prevotella oralis* (*Poralis)*, which did not (supplementary text and figure S5). We aimed to find molecules with (a) significant differences between *Fn* and other bacteria, and (b) with known onco-suppressive effects. Metabolomic analysis revealed that, compared to either *Pging* or *Poralis*, *Fn* produced high levels of butyrate. Butyrate, a short-chain fatty acid (SCFA), promotes differentiation and induces apoptosis or growth arrest mediated by histone deacetylase (HDAC) inhibition and Warburg effect reversal.[22] We did not find other differentially-secreted molecules with established oncosuppressive properties. To characterise the genomic butyrate pathway capacity of *Fn* and compare it to *Pging*, we assessed and compared the genomes of ATCC 25586 (*Fnn*, which we used in our experiments), ATCC 51191 (the *Fna*2 type strain) and ATCC 33277 (*Pging* type strain). We found that *Pging* lacks key upstream and terminal components of the lysine-associated CoA-transferase pathway observed in *Fn*, consistent with its reduced butyrate secretion observed in metabolomic analyses (Figure 3C, summary: supplementary figure S6). These results align with independent studies indicating that *Pging* uses a more fragmented route (via succinate semialdehyde/4-hydroxybutyrate and multiple CoA transferases) for butyrate production compared with its more canonical pathways for other SCFAs.[23]

Because amino acid fermentation and SCFA production can alter extracellular pH, we assessed the pH of bacterial supernatants. *Fn* caused modest acidification, while *Poralis* more significantly acidified the medium and *Pging* did not significantly change it (Figure 3D). This result indicates that bacterial pH modulation is unlikely to affect HNC killing.

We confirmed the saccharolytic properties of *Fn* and *Poralis*, which significantly consumed glucose, whereas the asaccharolytic *Pging* did not (Figure 3B). To further evaluate whether bacterial glucose depletion and/or pH impacted HNC killing, we treated HNC cells with either sterile growth medium (BHI) or Fn supernatant, together with rising concentrations of glucose, under neutral (pH 7.2), acidic (pH 6.5) or alkalinised (pH 7.5) conditions (Figure 3E). Glucose supplementation increased HNC viability in BHI-treated controls. In the presence of *Fn* supernatant, glucose supplementation did not significantly alter viability under neutral pH conditions. However, under acidic conditions, supplementation with high glucose concentration (10 mM) significantly increased HNC viability compared with glucose-free conditions (P=0.01), indicating partial attenuation of *Fn* supernatant cytotoxicity. Despite this effect, *Fn* supernatant remained significantly more cytotoxic than glucose-matched controls. Together, these findings indicate that Fn-mediated HNC cytotoxicity is not driven by glucose depletion, but can be modulated by extracellular glucose availability in a pH-dependent manner.

To evaluate the functional impact of metabolites identified in the *Fusobacterium nucleatum* secretome, we exposed two HNC cell lines and a patient-derived organoid to *Fn* supernatant (Figure 3F). Based on our NMR metabolomics data, we quantified the concentrations of microbial fermentation products within Fn supernatant including short-chain fatty acids (SCFAs) and formate. We then generated solutions containing butyrate, formate or propionate at concentrations matched to those measured in Fn supernatant. Exposure to *Fn* supernatant or butyrate alone resulted in comparable reductions in HNC viability, whereas formate and propionate had no significant effect. Although the full SCFA combination reduced viability to a similar extent as *Fn* supernatant, omission of butyrate from the mixture abolished this effect. These findings indicate that butyrate is the principal metabolite mediating *Fn*-induced HNC cell killing.

Because *Fn*-mediated HNC killing was significantly attenuated by irradiation, we performed NMR spectroscopy on bacterial supernatant derived from cultures exposed to 10Gy irradiation. Irradiation resulted in a marked reduction in butyrate concentrations within the supernatant (Figure 3G, full profiles: supplementary figure S7) despite no significant differences in bacterial density. The radiation-mediated reduction of this key metabolite coupled with the associated reduction in HNC cytotoxicity with partial radiation-induced *Fn* killing (figures 2N/O) support the hypothesis that butyrate is a principal driver of *Fn*-induced HNC killing.

To further interrogate the role of butyrate production in mediating HNC cytotoxicity, we obtained a previously described *Fn* enoyl-CoA hydratase mutant (FN0271), newly generated in the ATCC 23726 background.[9] NMR metabolomics (Figure 3H, full profile: supplementary figure S8) showed that butyrate production was 24.36% lower in the mutant compared with its isogenic wildtype (Fn 23726). In experiments using live bacteria (MOI 10 or 100) washed in PBS prior to infection, HNC killing was significantly attenuated with the mutant strain (figures 3I/J), supporting a contributory role of *Fn*-produced butyrate in HNC killing. Interestingly, at high MOI, FN0271 caused an increase of HNC viability compared to control, raising the possibility that butyrate may counterbalance other pro-survival or oncoprogressive effects of Fn (Figure 3J).

Given the observed cytotoxic effects of butyrate in co-culture experiments, we next investigated *Fusobacterium*-associated butyrate biosynthesis potential in the MicroLearner cohort. Shotgun metagenomic sequencing was performed on salivary samples from the MicroLearner cohort to enable high-resolution taxonomic and functional profiling. For each patient, microbial metabolic pathways describing the salivary microbiota functional potential were inferred using the HUMAnN3 pipeline. Pathway abundance data were integrated with PFS metadata. Twenty-nine pathways common to *Fn* and *Fper* and not present in *Poralis* were identified. Among these, *L-lysine fermentation to acetate and butanoate* was the sole pathway associated with butyrate production. *Fusobacterium*-contributed abundance of this pathway was significantly enriched in FusoHI compared with FusoLO patients (Figure 3K). This enrichment persisted after normalising the *Fusobacterium*-specific pathway abundance to the total microbial community contribution to the same pathway (Figure 3L), suggesting that higher *Fusobacterium* abundance is associated with increased butyrate biosynthesis potential across the salivary microbiome.

Collectively, these results indicate a dominant role for butyrate in *Fn*-mediated HNC killing which may be linked to improved survival.

### *Fn* mediates butyrate-induced early intrinsic apoptosis and growth suppression

Building on our findings implicating *Fusobacterium*-associated butyrate production in HNC cytotoxicity, we next sought to define the cellular response and mode of cell death induced in HNC.

HNC (TR146 cell line) was exposed to either *Fn* supernatant, an equivalent concentration of purified butyrate, or uninoculated BHI (control). Following an 18 hour incubation, cells were stained with markers of apoptosis (annexin V) and advanced apoptosis/necrosis (propidium iodide) and analysed by flow cytometry (gating strategy: supplementary figure S9). Exposure to butyrate or *Fn* SN reduced overall viability compared with control, although this did not reach statistical significance (p=0.11). Importantly, sufficient viable cells remained for analysis across conditions (supplementary figure S10). *Fn* supernatant and butyrate similarly increased the proportion of apoptotic cells (Figure 4A-B). Notably, *Fn* supernatant exposure caused a greater shift towards late apoptosis compared with butyrate alone, consistent with more advanced apoptotic progression. Together, these findings indicate that *Fn*-derived butyrate is a key driver of early intrinsic apoptosis in HNC, while additional components of the bacterial secretome may potentiate progression to later apoptotic stages.

**Figure 4.**
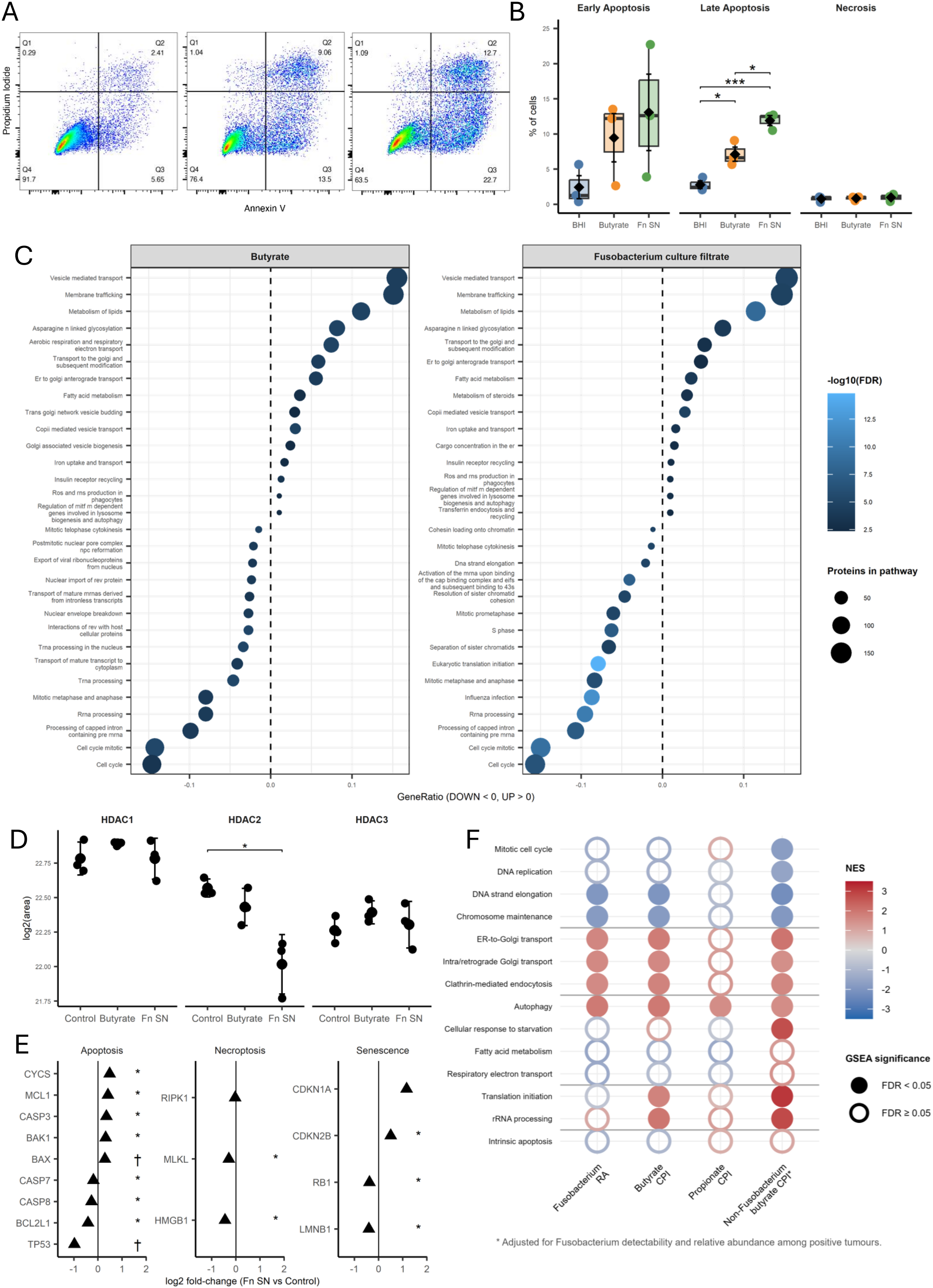
*Fusobacterium* mediates butyrate-induced early intrinsic apoptosis and growth suppression. (A-B) Flow cytometric analysis of TR146 HNC cells following 18-hour exposure to control BHI medium, purified butyrate (matched to the concentration measured in Fn SN), or Fn SN. Cells were stained with annexin V (x axis) and propidium iodide (PI; y axis) to assess apoptosis and necrosis. A: Representative flow cytometry plots of TR146 HNC cells. B: Quantification of early apoptosis (annexin V⁺/PI⁻), late apoptosis (annexin V⁺/PI⁺) and necrosis (annexin V⁻/PI⁺) across treatment conditions. Fn SN and butyrate increased apoptotic populations compared with control. (C) Pathway enrichment analysis of differentially expressed proteins in TR146 cells 24 hours after exposure to butyrate (left) or Fn SN (right). Both conditions produced highly concordant signatures characterised by downregulation of cell cycle, mitosis, RNA processing and translation pathways, alongside upregulation of metabolic, mitochondrial and vesicular transport pathways. (D) Relative protein abundance of HDAC1–3 following butyrate or Fn SN exposure demonstrated no consistent downregulation of HDAC expression, concordant with post-expression HDAC inhibition as observed with butyrate toxicity. (E) Differential expression of selected apoptosis, necroptosis and senescence-associated proteins. Increased cytochrome C (CYCS), BAK1 and caspase-3, alongside reduced caspase-8, support activation of mitochondrial (intrinsic) apoptosis. Altered LMNB1 and CDKN2 expression is consistent with growth suppression and stress-associated cell cycle arrest. (F) Exploratory pathway-level comparison of tumour transcriptional programmes associated with microbial composition and inferred metabolic potential. Preranked Reactome GSEA was performed using moderated t-statistics from continuous limma regression models. Pathways were selected to illustrate biological processes relevant to experimental proteomic findings. CPI: community phenotype index (relative abundance-weighted estimate of the proportion of the microbial community predicted to possess a specific metabolic capability based on reference genomic data); RA: relative abundance.

We next performed mass spectrometry-based proteomics of TR146 HNC cells 24 hours after exposure to either *Fn* supernatant or purified butyrate. Pathway enrichment analysis was performed separately on significantly upregulated and downregulated proteins (padj < 0.05). Enriched pathways (p_adj_ <0.05, >5 genes) were identified separately for upregulated/downregulated gene sets. Both exposures produced a highly concordant signature consistent with butyrate being the dominant effector in *Fn*-induced cellular responses (Figure 4C). Across both conditions, there was a marked anti-proliferative programme characterised by down-regulation of cell cycle, mitosis, RNA processing and translation initiation. In parallel, we observed metabolic rewiring and organelle stress, particularly involving mitochondrial and secretory pathways, including upregulation of fatty acid/lipid metabolism, aerobic respiration, inter-organelle transport and autophagy-related transcription. Enrichment of pathways related to respiratory electron transport and mitochondrial fatty acid β-oxidation further supports mitochondrial metabolic stress. Consistent with butyrate-mediated HDAC inhibition, neither butyrate nor *Fn* supernatant caused HDAC1-3 downregulation, except for a modest but significant reduction in HDAC2 with *Fn* SN (Figure 4D). Significant (q<0.05) increase in caspase-3, cytochrome-C, BAK1 and borderline increase in BAX (q<0.1), alongside reduced caspase-8, support engagement of mitochondrial (intrinsic) apoptosis signalling (Figure 4E and supplementary figure S11). In parallel, decrease in LMNB1 and increase in CDKN2, which are features reported in stress-induced growth arrest states, support engagement of a non-proliferative cellular programme alongside apoptotic priming.[24] These proteomic changes are consistent with butyrate-mediated stress and cytostatic response that aligns with the early apoptotic commitment observed by flow cytometry.

We next inquired whether similar findings could be observed in human tumours. Using the TCGA cohort (n=143), we inferred butyrate and propionate biosynthetic potential of the tumour microbiome by calculating community phenotype indices (CPIs) using previously described genus-level bacterial metabolic phenotypes. CPIs measure the predicted prevalence of a metabolic capability across a microbiome sample. We then performed GSEA of tumour gene expression in relation to *Fusobacterium* relative abundance (RA), butyrate CPI, propionate CPI, and butyrate CPI excluding *Fusobacterium*-specific butyrate biosynthetic potential. Each predictor was modelled as a continuous variable. *Fusobacterium* RA and butyrate CPI revealed similar findings, including negative enrichment of DNA strand elongation (NES=−1.94 and −2.01, respectively, Padj<0.01 for both) and positive enrichment of ER-to-Golgi anterograde transport (NES=1.67 and 1.89, respectively, Padj<0.01 for both), clathrin-mediated endocytosis and autophagy. Similar findings were observed when excluding the contribution of *Fusobacterium* to the butyrate CPI and adjusting for its detectability and relative abundance, including negative enrichment of mitotic cell cycle (NES=−1.75, Padj<0.001) and positive enrichment of ER-to-Golgi anterograde transport (NES=2.03, Padj<0.001) and cellular response to starvation (NES=2.74, Padj<0.001). Associations with proliferation-related pathways were less apparent and non-significant for propionate CPI, although they were generally directionally concordant with butyrate-related ones. Although as expected not all findings in cell culture models were recapitulated in human tumours, the transcriptional features associated with inferred microbial butyrate biosynthetic potential mirrored several of the proteomic findings, including those relating to cell proliferation, vesicular trafficking and cellular stress, suggesting biological relevance of experimental findings in human HN-SCC.

## DISCUSSION

*Fusobacterium* (particularly the *Fn* species) has been extensively associated with adverse outcomes in colorectal cancer, where its presence has been linked to tumour progression, immune modulation and poor prognosis.[25–27] In contrast, we identified that, in HNC, the presence of *Fusobacterium* is associated with better survival. Mechanistically, we revealed that *Fusobacterium* species kill HNC *in vitro* predominantly via butyrate-mediated apoptosis. In human HNC, transcriptional features associated with *Fusobacterium* abundance and inferred microbial butyrate biosynthetic potential mirrored several of our experimental findings. We additionally demonstrated that these effects may potentiate radiotherapy, though radiation-attenuated butyrate production suggests bidirectional therapeutic interactions.

Associations between *Fusobacterium* prevalence or abundance and improved survival metrics in HNC have been observed in several studies and in a pooled meta-analysis.[10,12,28,29] Our previously-reported study controlled for confounders such as smoking, disease stage and HPV status and results were consistently resilient.[13] We note that the MicroLearner study was not designed or powered to investigate associations between *Fusobacterium* abundance and clinical outcome, but rather to assess associations between the microbiome and radiation-induced toxicity. With 39 and 32 progression events in the overall and restricted cohorts, respectively, estimated statistical power to detect an HR of 0.5 was approximately 56% and 49%. The direction and magnitude of the observed associations, alongside their limited attenuation following clinical adjustment, are therefore of interest despite the relative uncertainty surrounding individual estimates. Additionally, although current literature is limited by heterogeneous sampling and detection methods, the direction of effect is concordant and contrasts with CRC. Interestingly, we and others previously showed that *Fusobacterium* is more abundant in HNC compared to normal mucosa.[13,30] This observation is directionally consistent with CRC, where *Fusobacterium* is frequently enriched in tumour tissue and faecal samples compared with healthy controls.[31,32] These findings suggest that the intratumoural effects of fusobacteria are site- and/or context-specific. This is most plausible comparing upper aerodigestive mucosa (where *Fn*/*Fper* are abundant commensals) with colorectum (rare in health, enriched in tumours).

We show that catabolic butyrate production is primarily responsible for *Fn*-mediated HNC killing. *Fn* produces the majority of the SCFAs via amino acid fermentation.[33] In contrast to colonocytes, upper aerodigestive tract epithelia do not rely on SCFA as a major energy source. Butyrate suppresses cancer proliferation and stimulates apoptosis via HDAC inhibition, but its effects are dose and context-dependent, with lower concentrations reported to induce senescence or promote proliferation *in vitro*.[34] However, our findings support the hypothesis that *Fusobacterium* is capable of causing HNC apoptosis, with significant reduction in viability observed even at low MOI without concurrent culture supernatant inoculation. Our findings in human tumours suggest that these effects may be relevant in patients and may extend beyond butyrate produced by *Fusobacterium*. Intra-tumoural *Fn* has been shown to produce substantial butyrate levels sufficient for immunotherapy potentiation via HDAC inhibition-mediated CD8⁺ T-cell PD-1 repression.[9] *Fusobacterium* abundance is typically orders of magnitude higher in the oral cavity/HNC region than in the colorectum.[35] It is thus biologically plausible that *Fusobacterium*-derived butyrate could mediate the tumouricidal effects observed in our HNC models. We also note reports that indicate the oncoprogressive effects of *Fn*. However, many experimental studies share limitations: (a) outcomes are often limited to indirect readouts such as oncogene or invasion marker expression, rather than direct assessment of cancer cell viability, proliferation or clonogenic survival; (b) exposures to *Fn* or other Fusobacteria are frequently short and/or pulsatile, whereas *in-vivo* colonisation of mucosal surfaces and tumours is typically chronic; (c) mouse models often do not control for polymicrobial infection.[36–39] Such approaches may preferentially capture early stress responses, which we also observed in the short term, characterised by activation of survival pathways as exposed cells attempt to adapt to metabolic stress, rather than longer-term consequences for cell fate. Our evidence suggests that, in some contexts, butyrate produced by *Fusobacterium* may counteract and even overwhelm onco-progressive effects.

We acknowledge limitations. The observational design of the clinical cohorts precludes definitive conclusions regarding causality and unmeasured confounders such as antibiotic use or dietary variation. Furthermore, PIs provide estimates of microbial biosynthetic potential rather than measurements of intratumoural metabolite concentrations, and the associated transcriptional findings should be interpreted as exploratory. Additionally, while *in vitro* models offer valuable mechanistic insights, they do not fully replicate the complexity of the tumour microenvironment. We recognise that single-fractionated radiotherapy does not accurately reflect clinical fractionated radiotherapy. Future studies using *in vivo* models will be essential to validate the anti-tumour effects of *Fusobacterium*-derived metabolites.

## CONCLUSION

We identify butyrate as a key cytotoxic metabolite derived from *Fusobacterium* species that promotes tumour apoptosis in HNC models. Our findings in human tumours suggest biological relevance of microbial butyrate biosynthesis in the context of the favourable prognostic association of *Fusobacterium* in HNC. These findings advance our understanding of microbe-tumour interactions and suggest that *Fusobacterium* species may have paradoxically beneficial effects in HNC, with potential translational implications. We add evidence to the argument that *Fusobacterium* may serve as a prognostic biomarker and its metabolic products, combined with its tumour niche targeting, may inform the development of future therapeutic or diagnostic strategies. More broadly, our findings highlight the potential of tumour-site-specific microbial profiling to guide the development of microbiome-informed cancer therapies.

## Acknowledgements

We thank the patients that provided their samples and data for this study. We acknowledge and thank insightful discussions with William Wade (King’s College London), Tony Curtis (King’s College London), Jeremy Carlton (King’s College London), Tony Ng (King’s College London) and Martin Forster (University College London), as well as support from the faculty and research staff at the Centre for Host-Microbiome Interactions at King’s College London. We also acknowledge support from the CRUK City of London Cancer Centre Award [CTRQQR-2021\100004], Guy’s Charity and Wilson + Olegario Philanthropy. J.I. acknowledges funding from Fondazione Regionale per la Ricerca Biomedica, grant ID 2721017 (MicBioRadio).

## AI disclosure

ChatGPT and Claude were used to assist with statistical programming, methodological review and manuscript editing. The authors reviewed and verified all AI-assisted output and take full responsibility for the work.

## Additional files

Supplementary materials. Supplementary text, Supplementary Tables 1–5, Supplementary Figures S1–S11 and supplementary Methods.

## Data availability

This study analyses publicly available datasets, including The Cancer Microbiome Atlas and The Cancer Genome Atlas as described in the Methods. It also includes novel data including processed *Fusobacterium* abundance and pathway-level data from the MicroLearner cohort, processed NMR metabolomics data and processed proteomics differential-abundance data. Unique newly generated data underlying reported analyses are provided as supplementary data files. Raw and processed proteomics and metabolomics datasets will be deposited in appropriate public repositories before publication. The underlying MicroLearner shotgun metagenomic sequencing dataset includes yet unreported broader community-level information beyond the scope of the present manuscript and is subject to ongoing analyses, ethics/consent restrictions and collaborator data governance. Access to raw MicroLearner metagenomic data will be considered upon reasonable request under an appropriate data use agreement, where consistent with participant consent and ethics approvals.

## Author contributions (CRediT taxonomy)

Anjali Chander: Conceptualization, Data curation, Formal analysis, Investigation, Methodology, Project administration, Visualization, Writing – original draft, Writing – review & editing.

Huile Lim: Data curation, Formal analysis, Investigation, Methodology, Visualization, Writing – review & editing.

Armando Giuseppe Licata: Data curation, Formal analysis, Methodology, Visualization, Writing – review & editing.

James Griffiths: Conceptualization, Formal analysis, Investigation, Methodology, Resources, Visualization, Writing – review & editing.

Aize Pellón: Conceptualization, Formal analysis, Investigation, Methodology, Visualization, Writing – review & editing.

Amy Coulson: Formal analysis, Investigation, Writing – review & editing.

Xiaoping Yang: Formal analysis, Methodology, Visualization, Writing – review & editing.

Steven Lynham: Formal analysis, Methodology, Writing – review & editing.

Adrien Le Guennec: Formal analysis, Methodology, Visualization, Writing – review & editing.

Victoria Butterworth: Conceptualization, Methodology, Visualization, Writing – review & editing.

Cynthia Sears: Methodology, Writing – review & editing. Gilad Bachrach: Methodology, Writing – review & editing.

Anita Grigoriadis: Investigation, Resources, Writing – review & editing. John Maher: Writing – review & editing.

Teresa Guerrero Urbano: Writing – review & editing. Mary Lei: Writing – review & editing.

Imran Petkar: Writing – review & editing.

Anthony Kong: Conceptualization, Methodology, Resources, Supervision, Writing – review & editing.

Ifigenia Vasiliadou: Methodology, Writing – review & editing.

Joseph Aduse-Opoku: Methodology, Supervision, Writing – review & editing. Julian Naglik: Resources, Supervision, Writing – review & editing.

Marzia Franceschini: Investigation, Writing – review & editing. Nicola Alessandro Iacovelli: Investigation, Writing – review & editing. Marica Zoppi: Investigation, Writing – review & editing.

Loris De Cecco: Investigation, Writing – review & editing.

Tiziana Rancati: Conceptualization, Data curation, Funding acquisition, Investigation, Methodology, Resources, Supervision, Writing – review & editing.

David Moyes: Conceptualization, Methodology, Resources, Supervision, Writing – review & editing.

Jacopo Iacovacci: Conceptualization, Data curation, Formal analysis, Investigation, Methodology, Resources, Supervision, Visualization, Writing – original draft, Writing – review & editing.

Miguel Reis Ferreira: Conceptualization, Data curation, Formal analysis, Funding acquisition, Investigation, Methodology, Project administration, Resources, Supervision, Visualization, Writing – original draft, Writing – review & editing.

