## Supplemental Data 1 for "*Fusobacterium* is associated with favourable survival in head and neck cancer and mediates tumour cytotoxicity through butyrate production"

**1 – Supplementary text**

***Fusobacterium*-mediated HNC cytotoxicity is modulated within polybacterial communities**.

To assess whether the effect of *Fusobacterium* was relevant within poly-microbial communities, we co-cultured HNC with either *Fn*, *Porphyromonas gingivalis* (*Pging*), *Poralis* or with polybacterial communities including two or all three bacteria, with separate experiments where bacteria were inoculated within their growth broth (supplementary figure 5A-B) or after being washed in PBS (supplementary figure 5C-D), which eliminates effects produced by pre-co-culture growth broth products. We observed a consistently significant reduction in HNC viability with *Fn*, but not with either *Pging* or *Poralis*, which interestingly caused increased HNC viability when bacterial cells were washed with PBS pre-inoculation (supplementary figure 5A/C). *Fn*-mediated HNC killing remained detectable within polybacterial communities but was significantly attenuated, particularly in co-cultures with *Pging* after PBS washing (Supplementary Figures S5B/D).

**2 – Supplementary tables**

**Supplementary Table 1. Summary demographics (TCMA HNSC)**

| Characteristics | | Total (*n*=157) |
| --- | --- | --- |
| Gender: % (*n*) | | |
|  | Male | 73 (114) |
|  | Female | 27 (43) |
| Age (years): mean (SD) | | 60 (13) |
| Median follow-up (months) | | 49 |
| Primary site: % (*n*) | | |
| Oral cavity |  | 67 (105) |
| Oropharynx |  | 17 (27) |
| Larynx |  | 14 (22) |
| Hypopharynx |  | 1 (2) |
| Lip |  | 1 (1) |
| Clinical AJCC stage: % (n) | | |
|  | I | 3 (4) |
|  | II | 22 (34) |
|  | III | 20 (31) |
|  | IV | 55 (87) |
|  | Stage data NA | 1 (1) |
| HPV status: % (n) | | |
|  | Positive | 22 (34) |
|  | Negative | 68 (107) |
|  | HPV status NA | 10 (16) |
| Treatment: % (*n*) | | |
| Radiotherapy | Received | 50 (79) |
|  | Not received | 34 (53) |
|  | Radiotherapy data NA | 16 (25) |
| Smoking exposure (pack-years): median (IQR) | | 40 (22.25–59.25) |
| Pack-years data NA: % (n) | | 45 (71) |

Abbreviations: NA: not available. SD: standard deviation. IQR: interquartile range. AJCC: American Joint Committee on Cancer. HPV status was derived from sequencing data. Stage IV includes IVA, IVB and IVC. Pack-years are summarised for patients with available data (n=86). Percentages are rounded to whole numbers.

**Supplementary Table 2. Summary demographics (TCMA COADREAD)**

| Characteristics | | Total (*n*=162) |
| --- | --- | --- |
| Gender: % (*n*) | | |
|  | Male | 49 (79) |
|  | Female | 51 (83) |
| Age (years): mean (SD) | | 66 (18) |
| Median follow-up (months) | | 49 |
| Primary site: % (*n*) | | |
| Cecum |  | 20 (33) |
| Ascending colon |  | 12 (19) |
| Transverse colon |  | 12 (20) |
| Descending colon |  | 1 (2) |
| Rectosigmoid junction |  | 1 (2) |
| Sigmoid |  | 22 (36) |
| Rectum |  | 26 (42) |
| Primary site NA |  | 5 (8) |
| Stage: % (*n*) | | |
|  | I | 21 (34) |
|  | II | 37 (60) |
|  | III | 28 (46) |
|  | IV | 12 (20) |
|  | Stage data NA | 1 (2) |
| Pathology: % (*n*) |  |  |
|  | Colon adenocarcinoma | 72 (117) |
|  | Rectum adenocarcinoma | 28 (45) |
| Treatment: % (*n*) | | |
| Radiotherapy | Received | 6 (10) |
|  | Not received | 73 (118) |
|  | Radiotherapy data NA | 21 (34) |

Abbreviations: NA: not available. SD: standard deviation.

**Supplementary Table 3. Cox regression analyses of overall survival**

**(TCMA HNSC cohort)**

| Variable / model | n | Deaths | HR (95% CI) | P |
| --- | --- | --- | --- | --- |
| **A. Primary multivariable model (see Figure 1C)** | | | | |
| *Fusobacterium* detectable | 140 | 60 | 0.327 (0.149–0.721) | 0.0056 |
| Age (per 10 years) | 140 | 60 | 0.953 (0.736–1.233) | 0.7130 |
| Male sex | 140 | 60 | 0.972 (0.539–1.755) | 0.9259 |
| HPV positive | 140 | 60 | 0.256 (0.077–0.853) | 0.0265 |
| Stage III–IV | 140 | 60 | 1.853 (0.915–3.752) | 0.0864 |
| Oropharynx | 140 | 60 | 1.122 (0.302–4.163) | 0.8635 |
| Larynx/hypopharynx | 140 | 60 | 0.886 (0.432–1.818) | 0.7415 |
| **B. Association with *Fusobacterium* detectability across models** | | | | |
| Unadjusted – full cohort | 157 | 74 | 0.376 (0.197–0.718) | 0.0030 |
| Unadjusted – complete cases | 140 | 60 | 0.363 (0.184–0.717) | 0.0035 |
| Primary multivariable model | 140 | 60 | 0.327 (0.149–0.721) | 0.0056 |
| Stratified by HPV status | 140 | 60 | 0.361 (0.163–0.797) | 0.0118 |
| Primary model – pathology subset | 137 | 59 | 0.327 (0.145–0.736) | 0.0069 |
| Additional adjustment for necrosis and tumour nuclei | 137 | 59 | 0.332 (0.147–0.751) | 0.0081 |
| Stratified by tissue source site | 140 | 60 | 0.442 (0.182–1.077) | 0.0725 |
| Primary model – smoking subset | 80 | 35 | 0.199 (0.058–0.680) | 0.0100 |
| Additional pack-years adjustment | 80 | 35 | 0.199 (0.058–0.685) | 0.0105 |
| Firth-penalised regression | 140 | 60 | 0.320 (0.151–0.722) | 0.0072 |

Complete cases refers to patients with full data available for the variables included in the respective models. Reference categories: undetectable *Fusobacterium*, female sex, HPV negative, stage I–II and oral cavity. HRs in panel B compare detectable with undetectable *Fusobacterium*. All adjusted models include the primary clinical covariates; HPV is stratified rather than entered as a covariate where indicated. Firth estimates use profile-likelihood CIs and P values; other estimates use Wald CIs and P values.

Leave-one-out analysis: sequential exclusion of each of the 12 undetectable patients yielded HRs of 0.266–0.384 (P=0.0014–0.0213). The global proportional hazards test yielded P=0.430 for the primary model (HPV-specific P=0.046) and P=0.85 for the HPV-stratified model.

Abbreviations: HR: hazard ratio. CI: confidence interval. HPV: human papillomavirus. n: number of patients.

**Supplementary Table 4. Demographics of the MicroLearner cohort**

| Characteristics | | Total (n=176) |
| --- | --- | --- |
| Gender: % (n) | | |
|  | Male | 73% (128) |
|  | Female | 27% (48) |
| Age: mean (SD) | | 58 (12) |
| Median follow-up (months) | | 39 |
| Primary site: % (n) | | |
| Oral cavity |  | 9% (16) |
| Oropharynx |  | 43% (75) |
| Larynx |  | 9% (16) |
| Hypopharynx |  | 2% (4) |
| Nasopharynx |  | 28% (50) |
| Paranasal sinuses |  | 4% (7) |
| Nasal cavity |  | <1% (1) |
| Salivary gland |  | 3% (6) |
| Lacrimal gland |  | <1% (1) |
| Stage | | |
|  | I | 3% (6) |
|  | II | 9% (16) |
|  | III | 27% (47) |
|  | IVA | 42% (74) |
|  | IVB | 15% (27) |
|  | IVC | 0% (0) |
|  | Stage data NA | 3% (6) |
| Treatment | | |
| Surgery | Received | 37% (65) |
|  | Not received | 63% (111) |
| Radiotherapy | Received | 100% (176) |
|  | Not received | 0% (0) |

Abbreviations: NA: not available. SD: standard deviation. NOS: Not otherwise specified.

**Supplementary Table 5. Cox regression and sensitivity analyses**

**(MicroLearner cohort)**

| Variable / model | n | Events | HR (95% CI) | P |
| --- | --- | --- | --- | --- |
| **A. Original ROC-derived threshold (1.988%)** | | | | |
| Original HNC cohort – unadjusted | 176 | 41 | 0.594 (0.322–1.097) | 0.0959 |
| Mucosal HNC – unadjusted (Fig. 1G) | 169 | 39 | 0.537 (0.286–1.008) | 0.0528 |
| Mucosal HNC – adjusted | 169 | 39 | 0.580 (0.307–1.098) | 0.0943 |
| Restricted – unadjusted (Fig. 1H) | 108 | 32 | 0.413 (0.203–0.838) | 0.0143 |
| Restricted – adjusted | 108 | 32 | 0.430 (0.210–0.880) | 0.0210 |
| **B. Anatomical subsite sensitivity analyses** | | | | |
| NPC only | 50 | 13 | 0.287 (0.093–0.882) | 0.0294 |
| Non-NPC, restricted | 58 | 19 | 0.591 (0.237–1.474) | 0.2596 |
| **C. Alternative abundance thresholds** | | | | |
| Mucosal HNC – median (2.566%) | 169 | 39 | 0.706 (0.375–1.333) | 0.2831 |
| Mucosal HNC – median, adjusted | 169 | 39 | 0.738 (0.390–1.397) | 0.3508 |
| Restricted – median (2.495%) | 108 | 32 | 0.509 (0.248–1.043) | 0.0651 |
| Restricted – median, adjusted | 108 | 32 | 0.541 (0.262–1.117) | 0.0970 |

| Variable / model | n | Events | Overall P | Non-linearity P |
| --- | --- | --- | --- | --- |
| **D. Continuous *Fusobacterium* RA (natural cubic splines, 3 df)** | | | | |
| Mucosal HNC – adjusted | 169 | 39 | 0.2602 | 0.1354 |
| Restricted – unadjusted (Fig. 1I) | 108 | 32 | 0.0748 | 0.0325 |
| Restricted – adjusted | 108 | 32 | 0.1068 | 0.0473 |

Mucosal HNC excludes salivary and lacrimal gland malignancies; restricted additionally excludes HPV-positive OPC. All HRs compare high versus low *Fusobacterium* RA. Adjusted models include disease group (NPC, HPV-negative OPC, HPV-positive OPC where applicable, and other mucosal HNC as reference).

Spline P values are from likelihood ratio tests against models without RA (overall) or with linear RA (non-linearity). NPC × abundance group interaction: likelihood ratio P=0.1496 (mucosal HNC) and P=0.3892 (restricted). Schoenfeld residual tests showed no significant PH violation in the principal ROC, adjusted median and adjusted spline models (global P≥0.148).

Abbreviations: HR: hazard ratio; CI: confidence interval; RA: relative abundance; ROC: receiver operating characteristic; NPC: nasopharyngeal cancer; OPC: oropharyngeal cancer; HPV: human papillomavirus; HNC: head and neck cancer; PH: proportional hazards; df: degrees of freedom.

**2 – Supplementary figures**

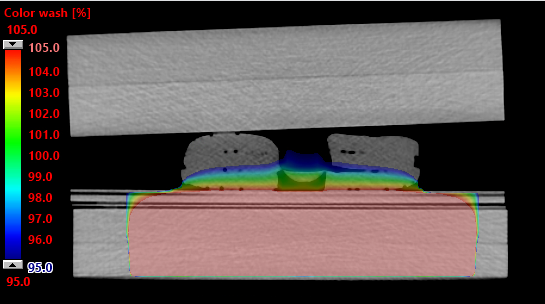

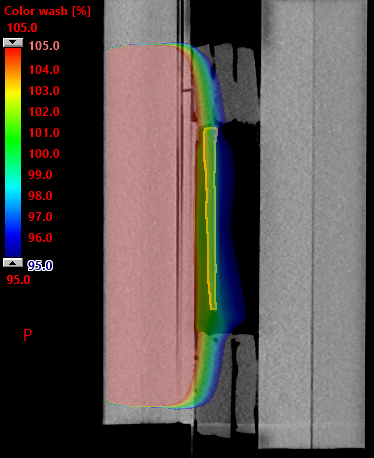

A

B

**Figure S1:** Treatment planning system visualisation showing homogeneous 100% isodose coverage of the bacterial suspension within the Falcon tube (axial (A) and sagittal views (B)).

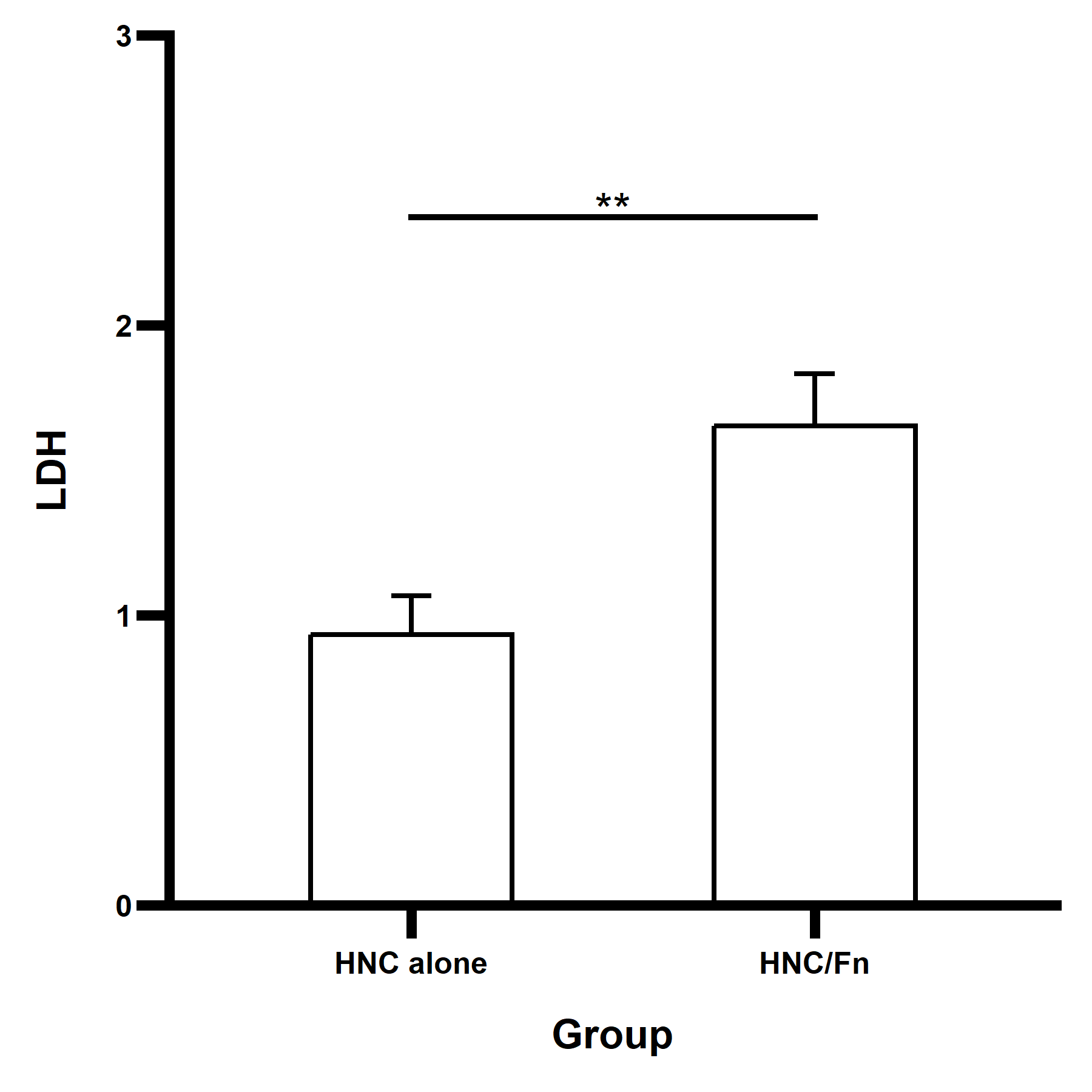

**Figure S2**: *F. nucleatum* causes HNC killing in 2D cell cultures (A). HNC (TR146 cell line) death measured by LDH release (higher values represent more OSCC killing) on day 5 of co-culture.

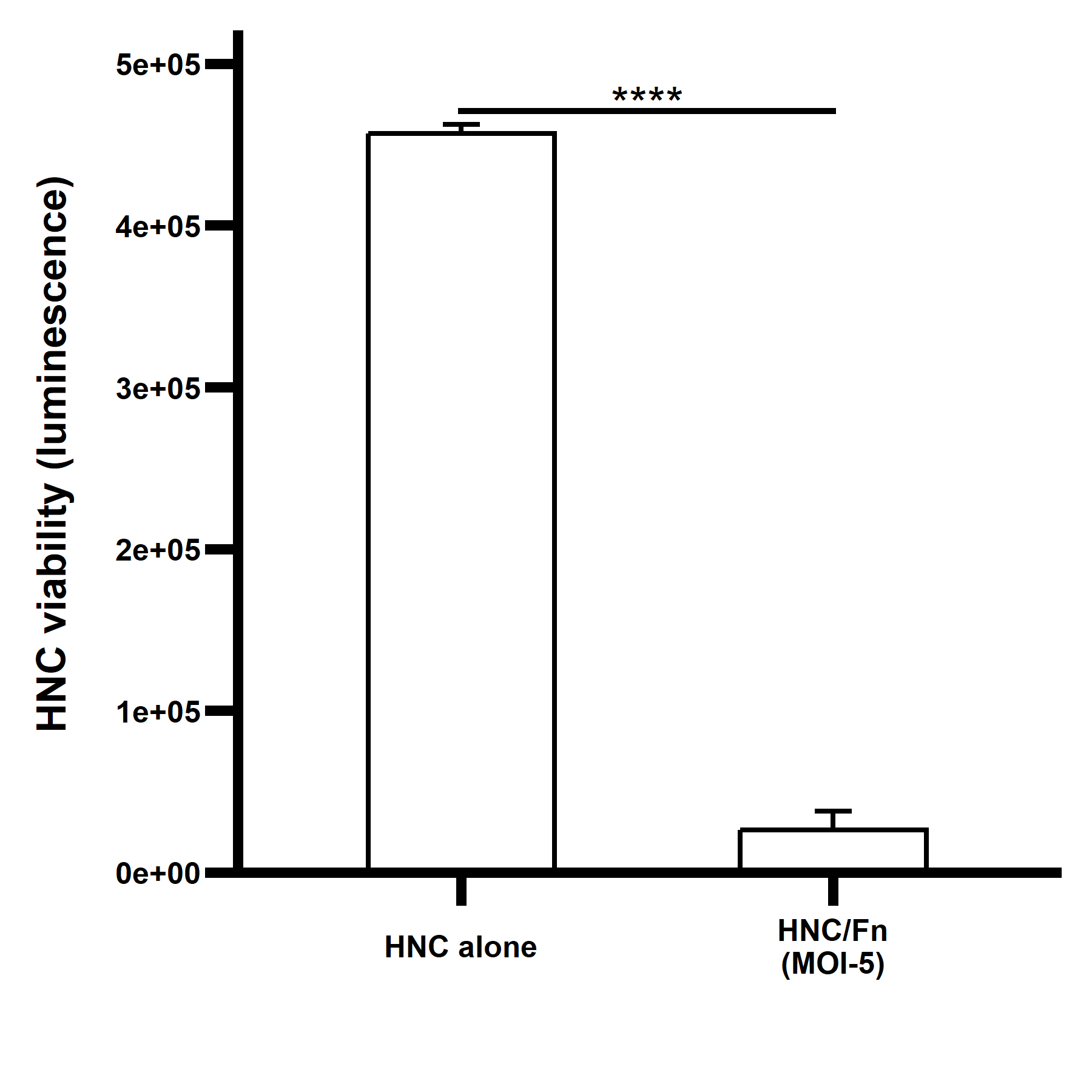

**Figure S3**: *F. nucleatum* causes HNC killing in 2D cell cultures (B). HNC (TR146 cell line) death measured by an ATP-based viability assay (higher values represent less HNC killing) on day 5 of co-culture.

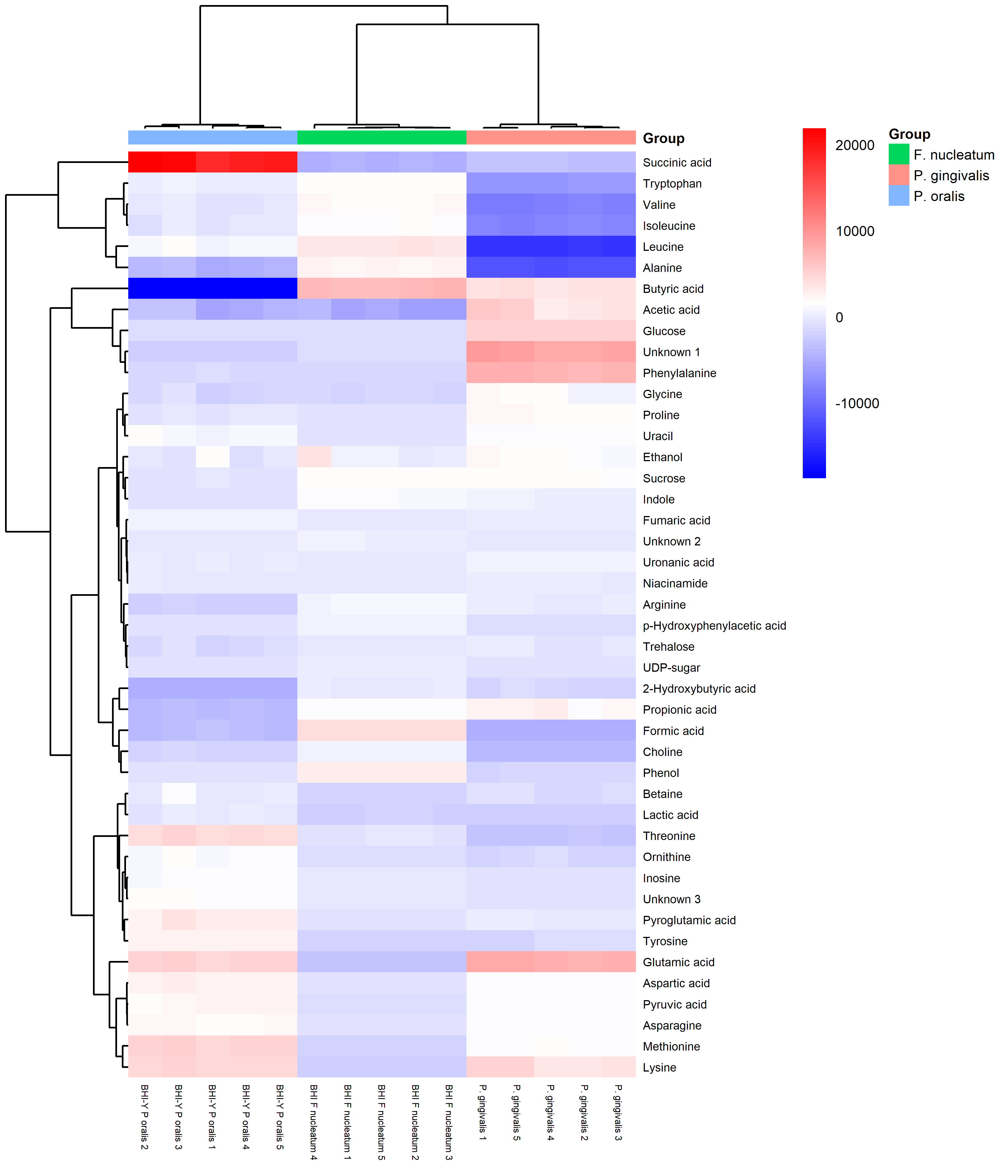

**Figure S4:** Metabolomic profiles of culture supernatants from *F. nucleatum*, *P. oralis* and *P. gingivalis*. Profiles were obtained by nuclear magnetic resonance spectroscopy from 5 biological replicates per species. The colour scale represents Pareto-scaled intensities.

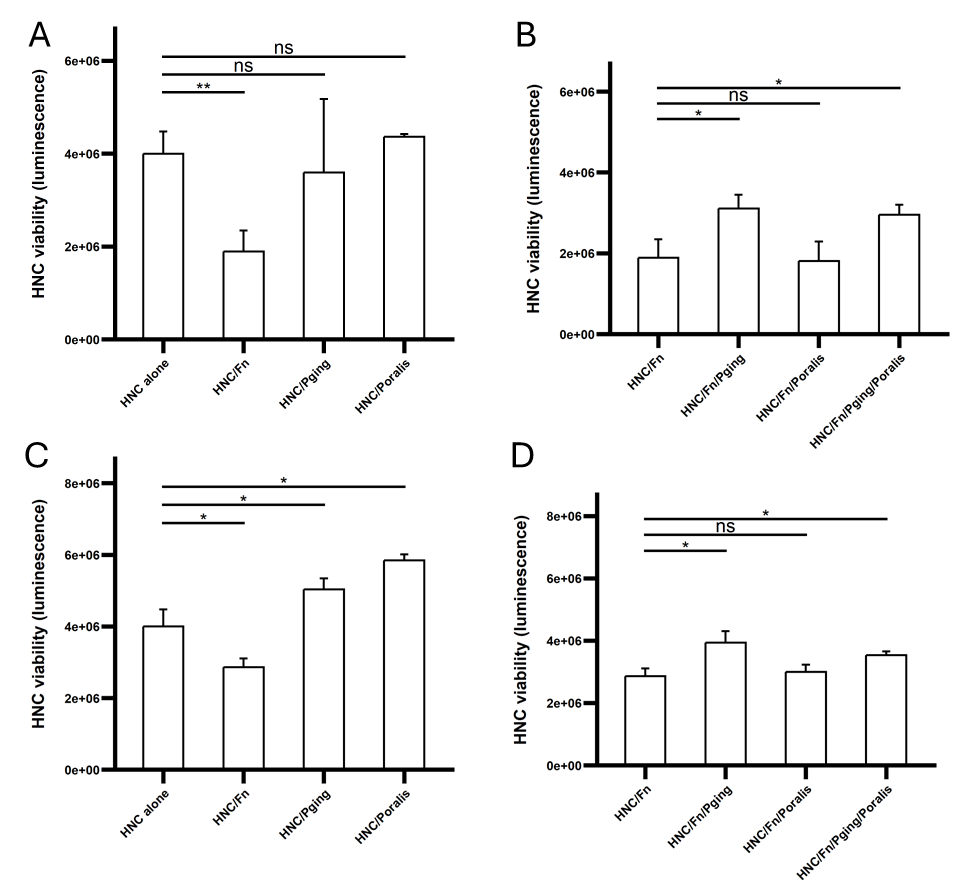

**Figure S5. *Fusobacterium*-mediated HNC cytotoxicity is modulated within polybacterial communities, consistent with differential survival in HNC patients. (A–B)** HNC cells were co-cultured with *Fusobacterium nucleatum* (*Fn*), *Porphyromonas gingivalis* (*Pging*), *Prevotella oralis* (*Poralis*), or polybacterial combinations, with bacteria inoculated in their growth broth. *Fn* significantly reduced HNC viability, whereas Pging and Poralis alone did not induce cytotoxicity (A). Within polybacterial communities, Fn-mediated killing remained detectable but was attenuated by *Pging* (B). **(C–D)** Parallel experiments were performed following PBS washing of bacteria prior to co-culture, eliminating effects attributable to pre-conditioned growth broth. Under these conditions, *Fn* continued to reduce HNC viability, whereas *Pging* and *Poralis* alone increased viability (C). Attenuation of *Fn*-mediated cytotoxicity was most evident in co-culture with Pging.

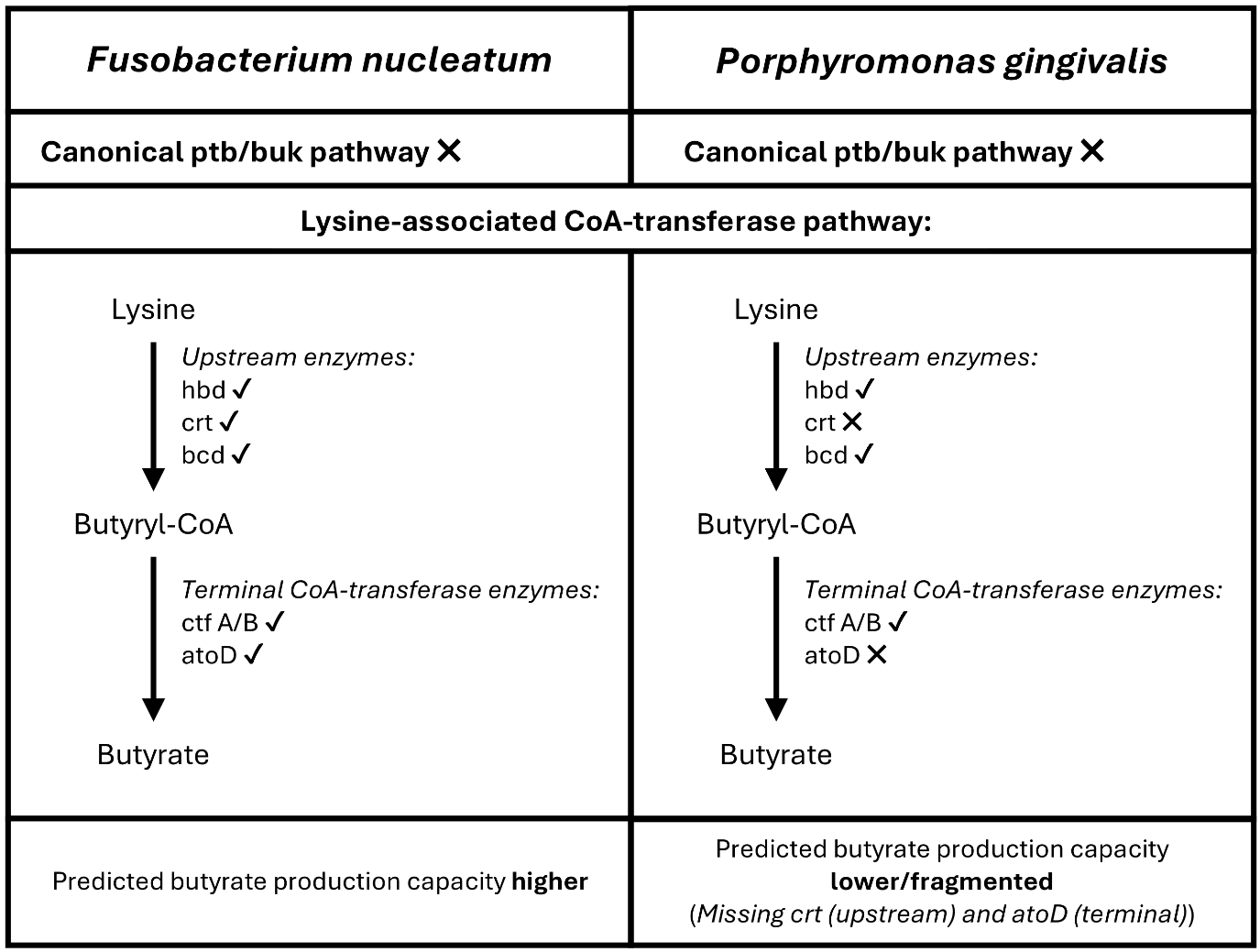

**Figure S6:** Summary of comparison of genomic butyrate-producing pathways of Fusobacterium nucleatum (ATCC 25586/ATCC 51191) and Porphyromonas gingivalis (ATCC 33277), indicating that *Fusobacterium nucleatum* has a higher predicted butyrate production capacity.

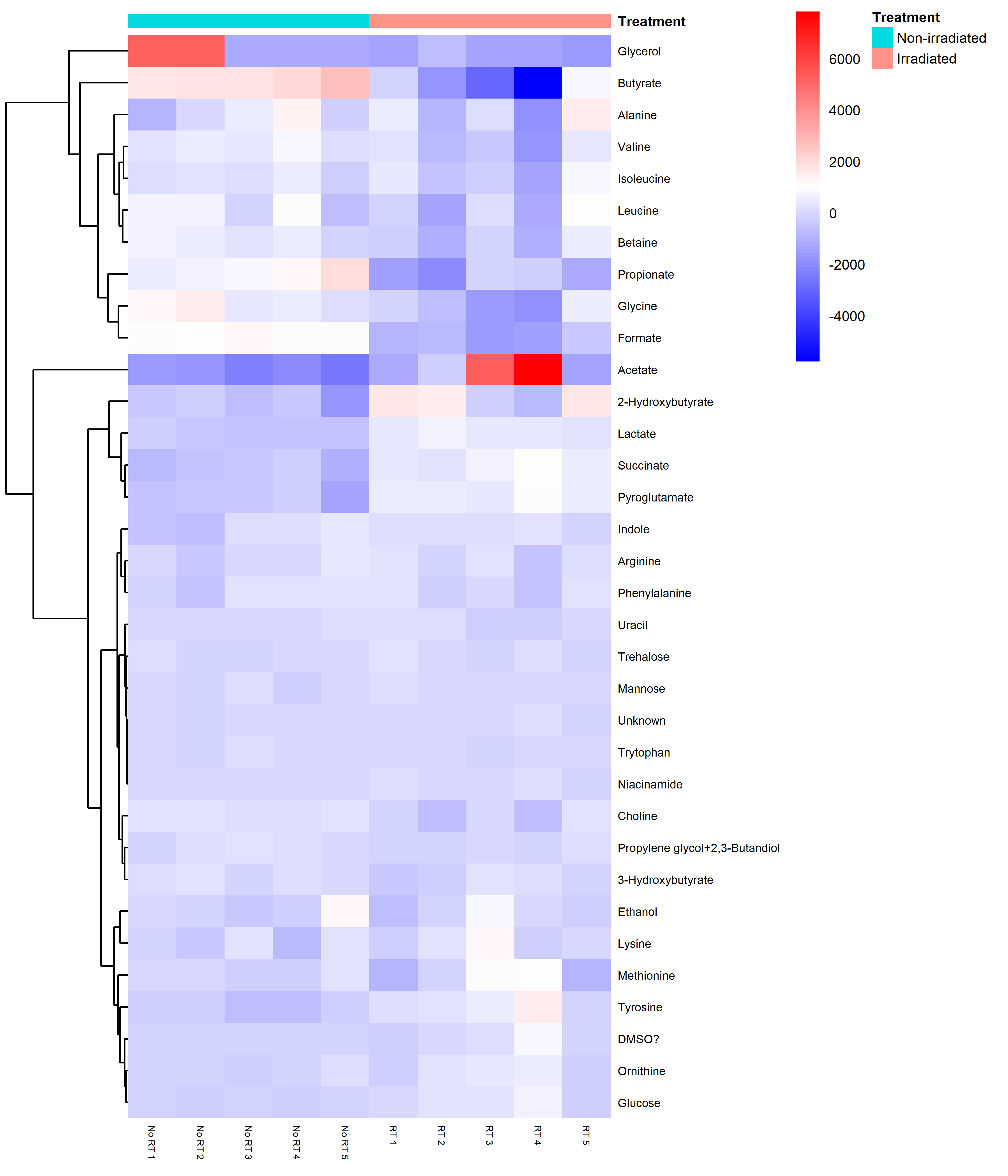

**Figure S7:** Metabolomic profiles of culture supernatants from *F. nucleatum*, before or after irradiation with 10Gy (single fraction). Profiles were obtained by nuclear magnetic resonance spectroscopy from 5 biological replicates per condition. The colour scale represents Pareto-scaled intensities.

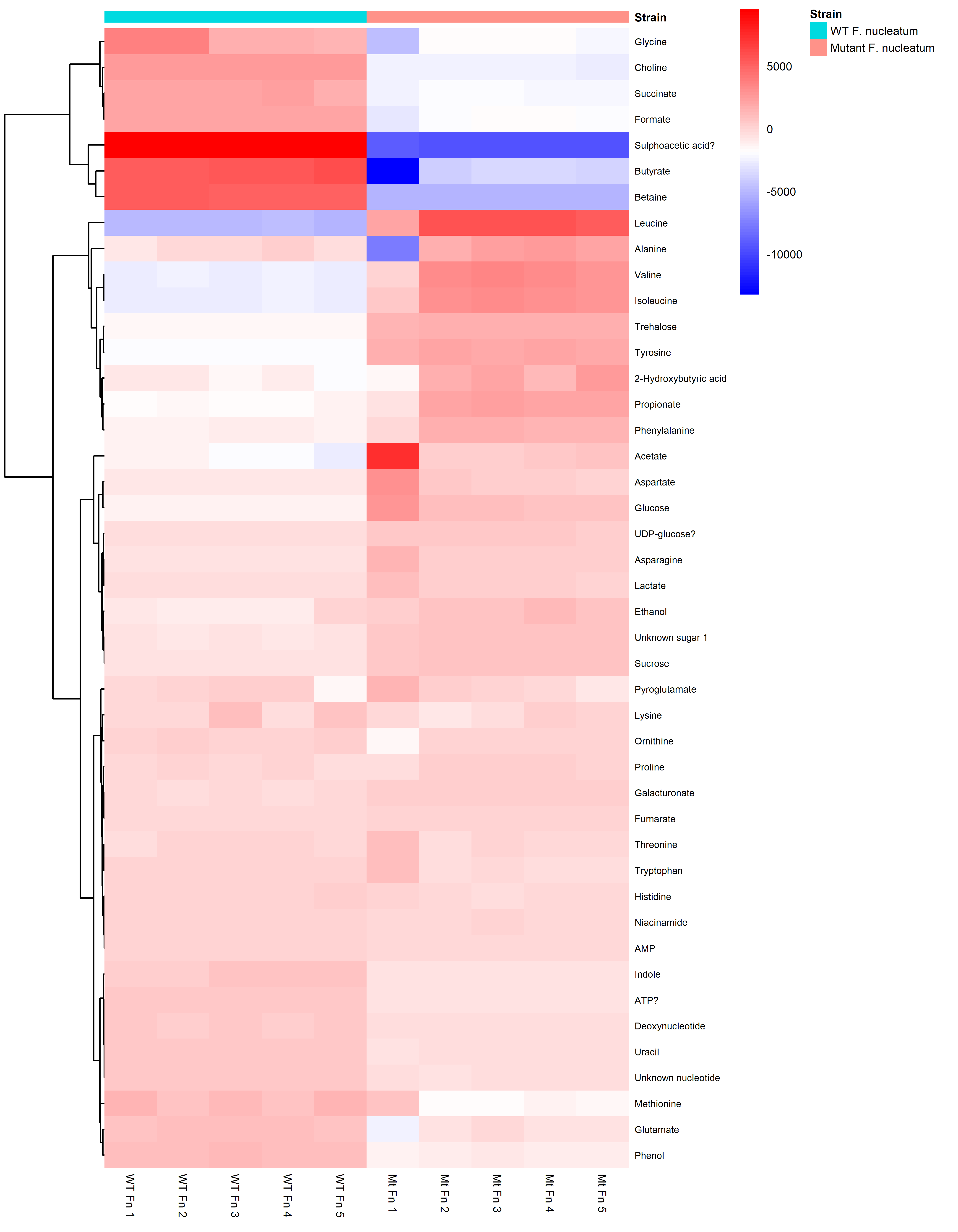

**Figure S8:** Metabolomic profiles of culture supernatants from wildtype and butyrate-deficient (mutant) *F. nucleatum*. Profiles were obtained by nuclear magnetic resonance spectroscopy from 5 biological replicates per condition. The colour scale represents Pareto-scaled intensities.

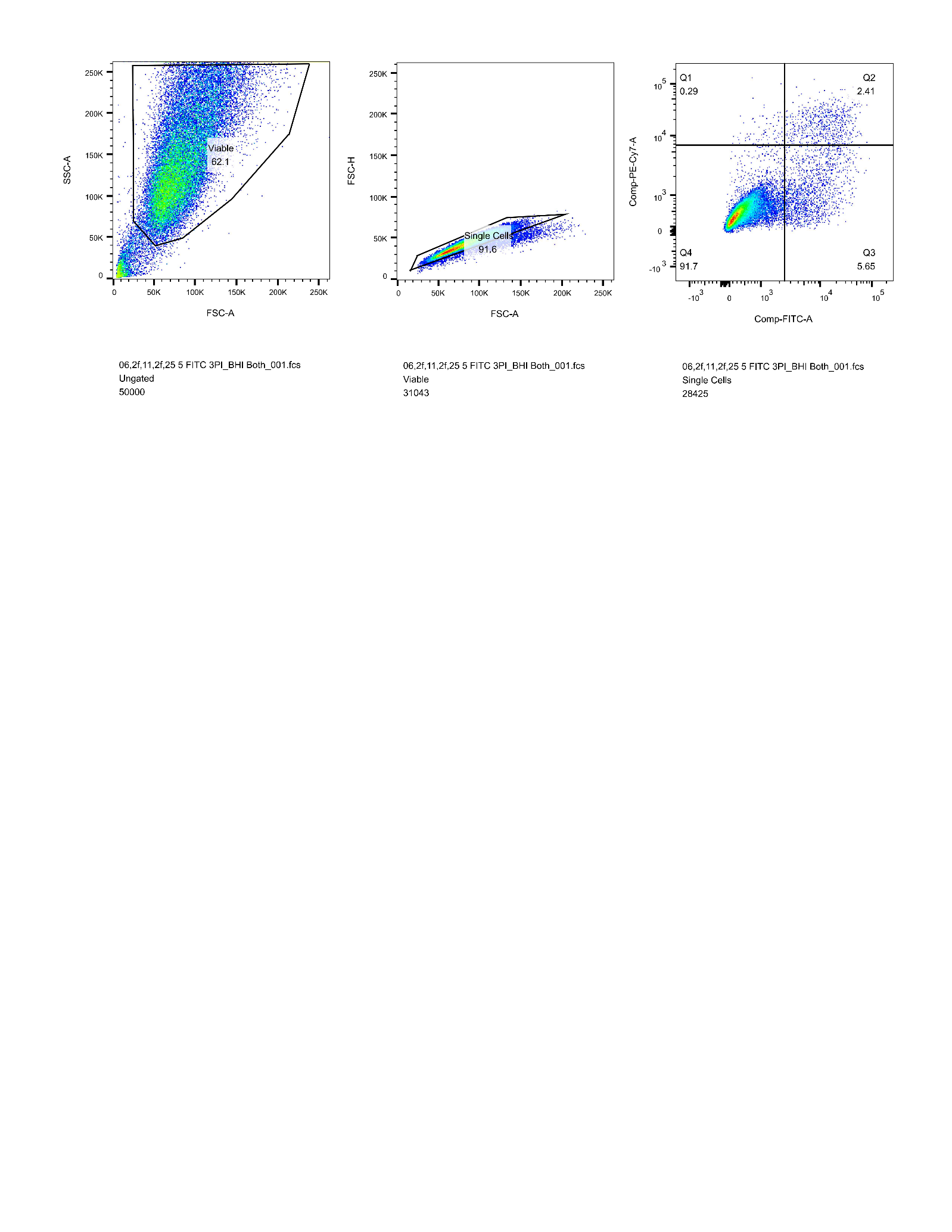

**Figure S9:** Flow cytometry gating strategy for apoptosis analysis. Representative gating strategy used for annexin V/propidium iodide (PI) apoptosis analysis in TR146 HNC cells. Cells were first gated on forward scatter (FSC-A) versus side scatter (SSC-A) to exclude debris and define the viable cell population (left). Doublets were excluded by gating on FSC-H versus FSC-A to isolate single cells (middle). Annexin V–FITC and PI staining was then assessed in the single-cell population to define early apoptotic (annexin V⁺/PI⁻), late apoptotic (annexin V⁺/PI⁺), necrotic (annexin V⁻/PI⁺) and viable (annexin V⁻/PI⁻) quadrants (right). The same gating strategy was applied uniformly across all experimental conditions.

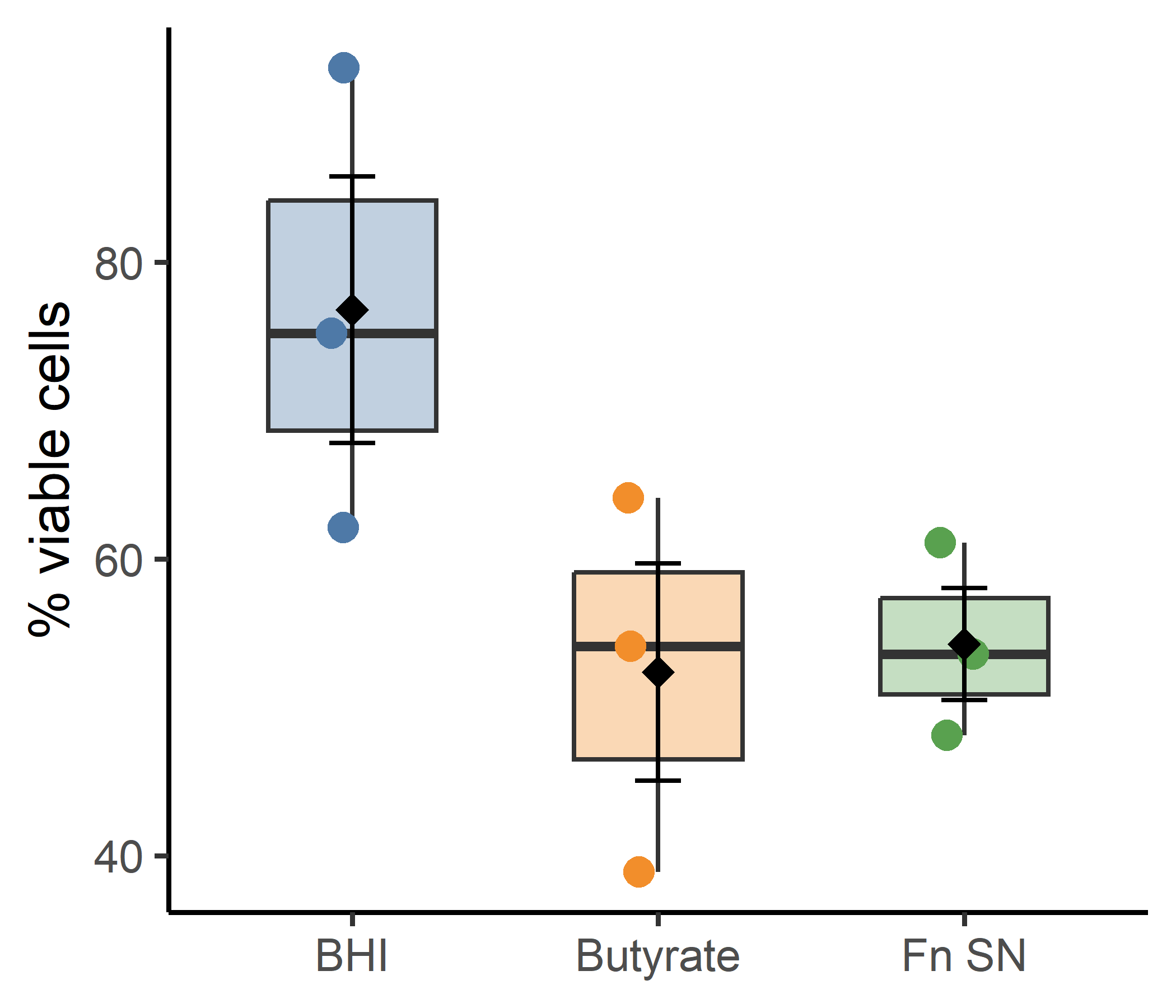

**Figure S10:** Percentage of viable cells at 18h following exposure to either brain heart infusion alone (BHI, control), butyrate or *Fusobacterium nucleatum* supernatant (Fn SN). Although differences were not statistically significant (*P* = 0.11), reduced viability was observed with butyrate and Fn SN. Enough cells were available for downstream flow cytometry analysis.

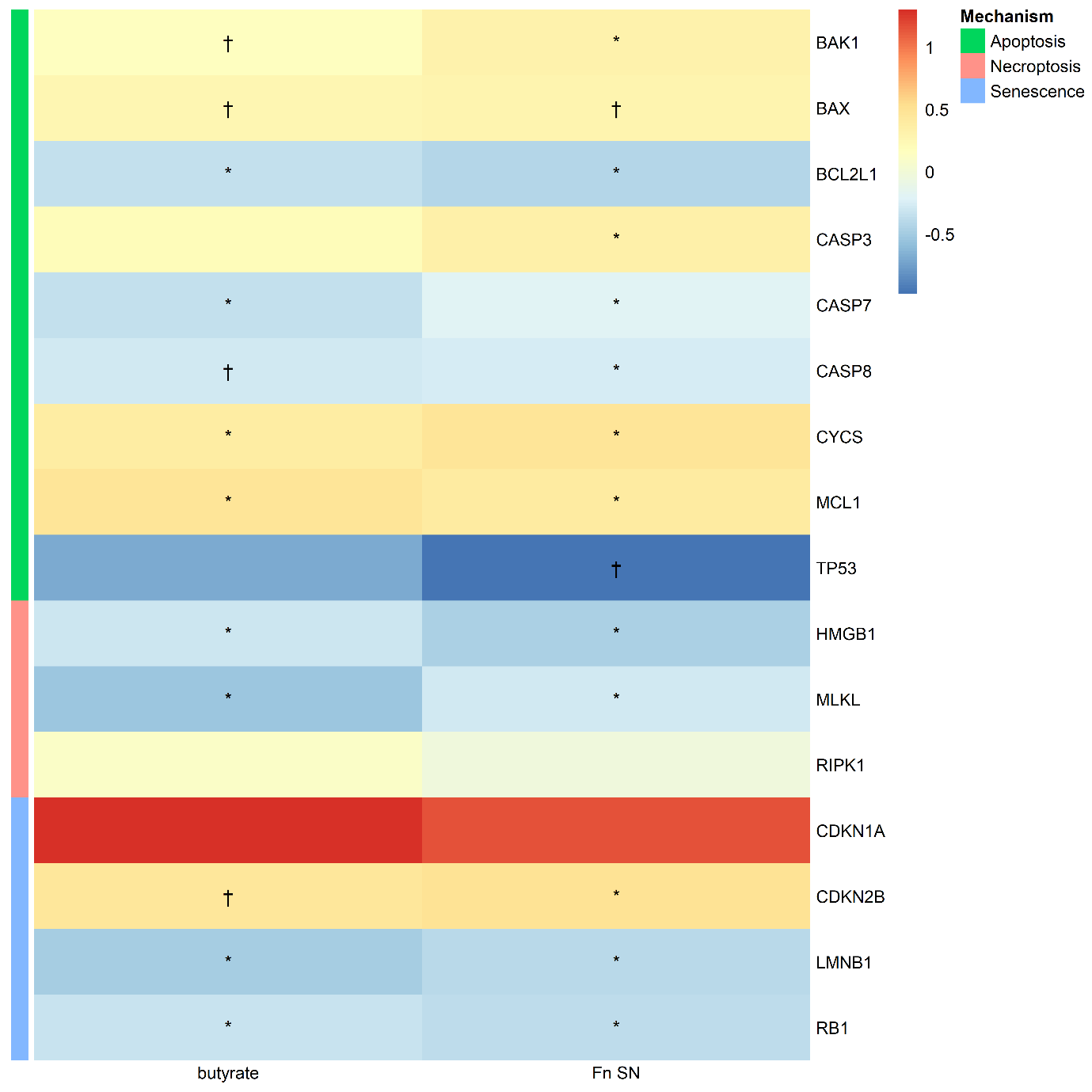

**Figure S11:** Cell death signatures (proteomics) of HNC cells (TR146 cell line) exposed to either butyrate or *F. nucleatum* culture supernatant. Profiles were obtained by mass spectrometry from 3 biological replicates per condition. The colour scale represents continuous quantitative intensities (areas).

**3 – Supplementary methods**

**Multivariate analysis**

Multivariable Cox proportional hazards regression was performed adjusting for age, sex, HPV status, clinical AJCC stage and anatomical subsite. HPV status was defined using sequencing-derived HPV data rather than TCGA-reported clinical HPV status. Age was modelled as a continuous variable, while clinical stage was dichotomised into stages I–II and III–IV. Analyses were restricted to patients with complete data for the variables included in each model. Tied event times were handled using Efron's method. Proportional hazards assumptions were assessed using scaled Schoenfeld residuals.

Sensitivity analyses included stratification by HPV status and tissue source site, additional adjustment for percentage necrosis, tumour nuclei and cumulative smoking exposure (pack-years), and Firth-penalised Cox regression to assess potential small-sample estimation bias. The influence of individual *Fusobacterium*-undetectable patients was assessed by sequentially excluding each patient and refitting the primary multivariable model. Where additional covariates reduced the number of evaluable patients, estimates were compared with those obtained using the primary model in the same patient subset.

**MicroLearner study - supplementary methods**

The study enrolled patients with HNC between February 2017 and February 2020. All patients were treated with high-dose radiotherapy with or without concurrent chemotherapy with curative intent (either primary or post-operative radiotherapy) at the Fondazione IRCCS Istituto Nazionale dei Tumori in Milan (Italy). Detailed information on patient- and treatment-related features were prospectively registered using standardized Case Report Forms (CRFs). Information on local/regional/distant relapse was prospectively collected at the end of treatment, at 3 and 6 months after treatment completion and then every 6 months until five years post-treatment. Human Papilloma Virus (HPV) status was determined by HPV DNA in situ hybridization.

***Radiotherapy and chemotherapy***

All patients received Volumetric Modulated Arc radiotherapy with photons X≥6MV and daily control of the set up using cone-beam CT according to institutional standards. Radiotherapy was delivered with simultaneous integrated boost at 2-2.2Gy/fraction. Total prescription doses in the radical definitive setting were 66-70.95Gy to the high-dose target and 58.6-66Gy and 54-59.4Gy to the intermediate and low-dose targets, respectively. In the post-surgery setting, patients received 60-70.95Gy to the high-dose target and 54-66Gy and 58.6-59.4Gy to the intermediate and low-dose targets. Irradiation targets and constraints to organs at risk followed international guidelines and institutional protocols. Patients received induction chemotherapy or concomitant chemotherapy as clinically indicated.

***Saliva Sample Collection and Processing***

Salivary samples (resting saliva) were collected using the OMNIgene•ORAL kit (DNA Genotek Inc. Ottawa, ON, Canada) and stored at +4°C before being delivered to the centralised laboratory for bacterial community characterisation analyses.  On arrival, DNA was extracted by QIAsymphony DSP Virus /Pathogen Midi kit (Qiagen) after mechanical lysis with silica beads, processed on a QIAsymphony station (Qiagen) and stored at -20°C in a dedicated biobank. One microgram of genomic DNA was employed to isolate the microbial DNA by using the NEBNext Microbiome DNA Enrichment Kit (New England Biolabs), which selectively binds and removes CpG-methylated host DNA. 250 ng of microbial DNA was used to construct a library for each saliva sample, following the manufacturer's instructions provided with the DNA Prep kit (Illumina). To assess library concentration and size, the dsDNA HS Assay Kit with a Qubit fluorometer (Thermo Fisher Scientific) and the TapeStation automated electrophoresis system (Agilent Technologies) were used, respectively. The library preparation kit protocol allows to pool together up to 96 samples through unique barcode indexes, with an expected average length of reads of 600 bp. For each batch of 96 samples, the libraries were diluted to a concentration of 2 nM and pooled. To guarantee thorough coverage and sequencing depth, the pool was loaded onto a 2 x 150 cycle 10B flow cell. The sequencing was conducted on a NovaSeq X Plus system (Illumina). Following demultiplexing, the sequencing data were subjected to a metataxonomic profiling workflow, as previously described.[46] Briefly, adapters and low-quality reads were removed using Trimmomatic (v. 0.33). A host decontamination step was then applied using the KneadData pipeline (v. 0.12.0) to filter out reads aligning to the human reference genome (T2T-CHM13v2.0). The retained non-host reads were classified using Kraken2 (v. 2.1.2), coupled with Bracken (v. 2.9) for accurate taxonomic abundance re-estimation.[47,48] Finally, the outputs were aggregated to generate a genus-level abundance matrix for downstream analysis.

***Statistical analysis of MicroLearner clinical outcomes***

Analyses were exploratory and aimed to investigate whether associations between *Fusobacterium* relative abundance (RA) and clinical outcomes were directionally concordant with those observed in TCMA. Patients with salivary and lacrimal gland malignancies were excluded from the principal analysis, but all patients with mucosal HNCs were retained. A further exploratory analysis was performed excluding patients with HPV-positive oropharyngeal cancers.

Progression-free survival (PFS) was calculated from treatment completion. Given that *Fusobacterium* was detectable in all salivary samples, an exploratory RA threshold was derived in the original cohort using receiver operating characteristic (ROC) analysis implemented in the pROC R package, maximising Youden's index. ROC analysis was based on binary progression status and did not account for censoring or follow-up duration. The resulting ROC-derived threshold was retained across all cohort subgroup analyses. Survival was evaluated using Kaplan–Meier estimates, log-rank tests and Cox proportional hazards regression. Multivariable Cox regression models incorporated disease group as defined in supplementary table 5. Potential effect modification by NPC status was assessed using likelihood ratio tests comparing models with and without an interaction term between NPC status and *Fusobacterium* abundance group. Sensitivity analyses also included stratification using cohort-specific median *Fusobacterium* RA.

To investigate potential non-linear associations independently of abundance threshold selection, *Fusobacterium* RA was modelled as a continuous variable using natural cubic splines with three degrees of freedom. Likelihood ratio tests comparing spline models with models without *Fusobacterium* RA and with models including RA as a linear term were used to assess the overall association and evidence of non-linearity, respectively. Spline analyses were repeated following adjustment for disease group. Relative hazards and pointwise 95% confidence intervals were calculated using sample-centred linear predictors. For visualisation, the displayed abundance range was restricted to the 2.5th–97.5th percentiles, but all patients contributed to model fitting.

Proportional hazards assumptions were assessed using scaled Schoenfeld residuals. Hazard ratios and corresponding 95% confidence intervals were derived from Cox regression models.

Statistical power was estimated using Schoenfeld's approximation, based on the observed number of progression events and relative group sizes defined by the original ROC-derived threshold, assuming fixed group allocation, a hypothetical hazard ratio of 0.5 and a two-sided significance level of 0.05.

***Analysis of microbial butyrate biosynthesis pathways (MicroLearner data)***

Shotgun metagenomic sequencing was performed on banked DNA extracted from MicroLearner salivary samples to enable high-resolution taxonomic and functional profiling. *Fusobacterium*-associated pathways involved in butyrate biosynthesis were identified using MetaCyc annotations. Microbial functional potential was inferred using the HUMAnN3 pipeline, which reconstructs pathway abundances from gene-level alignments to reference databases and enables taxon-stratified attribution at the genus and species level.

*Fusobacterium*-specific butyrate biosynthesis pathway abundance and microbiome-wide pathway abundance following community normalisation were compared between FusoHI and FusoLO patients.

**Genomic analysis of bacterial butyrate production pathways**

Whole-genome sequences of bacterial type strains as described were obtained from public repositories and annotated using Prokka (v1.15.6) and BLASTp (v2.16.0) as defined in supplementary methods. Annotation outputs were screened for genes involved in known bacterial metabolic pathways. Gene presence was initially assessed based on Prokka gene names and product annotations. Where key terminal enzymes were not annotated by Prokka, BLASTp (v2.16.0) was used to identify homologous proteins between genomes. The presence or absence of pathway components was summarised to provide a qualitative comparison of predicted pathway capacity across species.

**Preparation of bacterial cultures and supernatant**

Preparation of bacterial cultures followed previously published principles.[13] Further details are provided in supplementary methods. Fastidious anaerobe agar (FAA) was prepared by reconstituting FAA powder in 500ml of distilled water according to the manufacturer’s instructions. The medium was autoclaved at 121^o^C for 15 minutes, cooled to 50^o^C in a water bath and maintained at that temperature. In parallel, defibrinated horse blood was equilibrated to room temperature (~22^o^C) for 30 minutes. Under sterile conditions, 5% (v/v) defibrinated horse blood was added to the cooled FAA solution and gently mixed. The mixture was poured into sterile Petri dishes in 25ml aliquots and left to solidify.

*F. nucleatum* (*Fn*) was cultured by plating cryopreserved bacterial beads onto the prepared blood agar and incubating under anaerobic conditions for 72 hours in an anaerobic workstation (Don Whitley MACS MG1000, atmosphere composition: 80% Nitrogen, 10% Carbon dioxide and 10% Hydrogen). Colony identity was confirmed by PCR, amplicon purification and Sanger DNA sequencing.

Brain Heart Infusion (BHI) broth was prepared according to the manufacturer’s protocol and autoclaved at 121^o^C for 15 minutes. After cooling, 10ml aliquots were aseptically transferred into sterile universal containers and placed in the anaerobic workstation 48 hours prior to use to allow equilibration to anaerobic conditions. Once *Fn* had formed visible colonies on blood agar (after 48-72 hours), individual colonies were transferred into pre-equilibrated BHI broth using a sterile plastic loop. Cultures were incubated under anaerobic conditions for 18-24 hours until reaching logarithmic growth phase, as determined by a previously established growth curve.

To obtain cell-free supernatants, cultures were centrifuged at 2500 x g for 10 minutes. The resulting supernatants were filtered through 0.2µm membrane filters to remove residual bacteria and the bacterial pellet was discarded.

For experiments evaluating the role of proteinaceous components in *Fn*-mediated cytotoxicity, filtered supernatants were treated with proteinase K (final concentration: 100µg/ml) and incubated overnight (~17 hours) at 37^o^C. Enzymatic activity was inactivated by heating the supernatant to 95^o^C for 10 minutes in a water bath. Because proteinase K may not be completely heat-inactivated under these conditions, identically treated uninoculated BHI medium was included as a control.

*Fn* strains included ATCC 23726, ATCC 25586 and a *Fn animalis* strain (W1740) were obtained from the William Wade collection at King’s College London; strain identity was confirmed by 16S rRNA gene sequencing prior to use. Additional bacterial species included *Fusobacterium periodonticum* (ATCC 33693), *Porphyromonas gingivalis* (ATCC 33277) and *Prevotella oralis* (NCTC 11459), which were cultured and processed using the same protocol to ensure standardisation. For *P. gingivalis*, BHI medium was supplemented with 1% (w/v) haemin after autoclaving and cooling. For *P. oralis,* 0.5% (w/v) yeast extract was added to the BHI powder prior to reconstitution and autoclaving. After cooling, this medium was further supplemented with 10% (v/v) mucin, 10% FBS, 1% (v/v) menadione and 1% (v/v) haemin before bacterial inoculation.

**Metabolomics analysis**

Samples were analysed with Nuclear Magnetic Resonance (NMR) spectroscopy. Sample preparation and data acquisition are detailed in supplementary methods.

***Sample preparation***

A volume of 540µl of filtered bacterial supernatant was collected from each sample, as described above. Each supernatant sample was mixed with 60µl of deuterium oxide (D_2_O)-based phosphate buffer (pH 7.4) to yield a final volume of 600µl. The buffer contained 0.1 M NaH_2_PO_4_, 0.5 mM sodium trimethylsilyl-[2,2,3,3-d4]-propionate and 0.02–0.05% NaN_3_ in D_2_O.

Samples were transferred to 5mm Nuclear Magnetic Resonance (NMR) tubes for spectral acquisition.

***Nuclear Magnetic Resonance (NMR) spectroscopy***

Spectra were acquired using a Bruker Avance NEO 600 MHz spectrometer equipped with a TCI Cryoprobe Prodigy (Bruker), operated via a SampleJet autosampler. All spectra were acquired at 298 K. For each sample, a one-dimensional (1D) proton ^1^H Carr-Purcell-Meiboom-Gill (CPMG) spectrum was obtained, comprising 64 scans, an acquisition time of 2.62s, a relaxation delay of 4s, a total spin-echo delay of 80 ms and a spectral width of 20.13 ppm. Following acquisition, spectra were phase and baseline corrected and chemical shifts were referenced to the TrimethylSilylPropionate (TSP) signal at 0.0 ppm.

For metabolite identification, two-dimensional (2D) NMR spectra were acquired. These included a Total Correlation Spectroscopy (TOCSY) experiment, using the Bruker pulse sequence “dipsi2gpphzs”, modified to include presaturation. TOCSY parameters included 8 scans, 256 t_1_ increments, a spectral width of 13.7 ppm in both dimensions and a relaxation delay of 2s. Additionally, a Heteronuclear Single-Quantum Correlation (HSQC) experiment was performed, using the Bruker pulse sequence “hsqcetgpsisp2.2”, with 16 scans, 256 t_1_ increments, a spectral width of 210 ppm in the ^13^C dimension and 20.8 ppm in the ^1^H dimension and a relaxation delay of 1.75 s.

Metabolite identification was conducted by comparing chemical shifts and multiplicity patterns to established databases including the Human Metabolome Database and Biological Magnetic Resonance Data Bank.

***Cell viability assay***

Two-dimensional HNC cell line viability was assessed using the CellTiter-Glo 2.0® reagent (Promega). The reagent was thawed and equilibrated to room temperature. ATP standard curves were generated by serial 1:10 dilutions of ATP disodium salt in RPMI. For assay readout, wells were gently washed with pre-warmed PBS to remove non-adherent bacteria, after which 100 µL fresh RPMI and 100 µL CellTiter-Glo reagent were added. Plates were incubated on an orbital shaker for 10 minutes and lysates were transferred to opaque 96-well plates for luminescence measurement (integration time: 0.25-1s).

Three-dimensional patient-derived organoid viability was quantified using the Cell-Titer-Glo® 3D Cell Viability Assay (Promega) according to a modified protocol. The reagent was thawed at room temperature and diluted 1:1 with phosphate-buffered saline (PBS) to produce a working solution. Culture medium was carefully aspirated from each well prior to the addition of 150µl of the reagent mixture. Plates were incubated on an orbital shaker for 30 minutes to facilitate cell lysis and ATP release. Following incubation, additional mechanical disruption was performed by repeated pipetting to ensure complete matrix dissociation. Lysates were subsequently transferred to opaque 96-well plates and luminescence was measured using a plate reader with an integration time of 0.25-1s.

***Flow cytometry***

HNC cells were seeded at a density of 5 x 10^4^ cells per well in 48-well plates in 300µl RPMI medium supplemented with 10% FBS. Treatment groups included: (i) untreated control, (ii) HNC cells treated with 50µl *Fn* supernatant (prepared as described in the ‘*Preparation of bacterial cultures and supernatant*’ section) and (iii) HNC cells treated with 50µl of sodium butyrate (prepared as detailed in the ‘*2D and 3D co-culture preparation*’ section).

Following an 18-hour treatment period, co-culture supernatants were aspirated and cells were washed with 400µl of ice-cold PBS. After PBS removal, 120µl of pre-warmed Accutase (37^o^C) was added to each well and plates were incubated for 10 minutes at 37^o^C in a humidified incubator (5% CO_2_, 95% relative humidity) to facilitate cell detachment. Detached cells were transferred into FACS tubes. Samples were divided into the following staining conditions: unstained, Annexin V-FITC (BioLegend), Propidium iodide (PI; BioLegend) and dual-stained. Single-stained controls were included for compensation and gating.

To recover residual cells and halt Accutase activity, wells were washed with 200µl of RPMI supplemented with 20% FBS and the resulting suspension was added to the corresponding FACS tubes. Cells were centrifuged at 350 x g for 5 minutes at 4^o^C, washed once with FACS buffer (PBS, 3% FBS, 2mM EDTA) and centrifuged again under the same conditions. Pellets were resuspended in 200µl of cold Annexin V binding buffer.

Annexin V-FITC (5µl) was added to the relevant samples, which were then incubated on ice in the dark for 15 minutes. After incubation, 200µl of binding buffer was added to each sample, followed by centrifugation and resuspension in 150ul of fresh binding buffer. PI (2.5µl) was added to the designated tubes and left for no more than 15 minutes, prior to flow cytometric acquisition. Use of Annexin V and PI in parallel assists in defining early (Annexin V-Pacific Blue) and late stage apoptosis/necrosis (PI).

Samples were acquired using a BD FACSCanto II flow cytometer (BD Biosciences) equipped with appropriate fluorescence filters. Data were collected using BD FACSDiva software (BD Biosciences) and analysed using FlowJo. Data analysis was undertaken using FlowJo software. Single cells were identified using forward scatter area (FSC-A) versus height (FSC-H) plots to exclude doublets and debris was excluded using forward scatter (FSC) versus side scatter (SSC) gating. A bivariate dot plot of Annexin V-FITC (x-axis) vs PI (y-axis) was used to define cell viability and death stages as follows:

- Annexin-/PI– (lower left): viable HNC cells
- Annexin+/PI– (lower right): early apoptotic HNC cells
- Annexin+/PI+ (upper right): late apoptotic/secondary necrotic HNC cells
- Annexin-/PI+ (upper left): necrotic HNC cells

**Proteomics**

***Cell culture and treatment***

HNC (TR146 cell line) were seeded in 12-well plates at a density of 200,000 cells per well in 500µl RPMI medium supplemented with 10% FBS. After approximately 18 hours of incubation, the cells were treated with one of the following conditions: *Fn* supernatant (83.3µl), sodium butyrate (83.3 µl of a 33.47 mM solution) or untreated control. Following 24 hours of exposure, the culture medium was aspirated and the cells were gently washed twice with cold PBS.

***Cell lysis and protein preparation***

Cells were lysed in 200 µL RIPA buffer per well supplemented with protease inhibitor cocktail Set I (2 µL; Calbiochem/MilliporeSigma, 539131-1VL) and phosphatase inhibitor cocktail 2 (2 µL; Sigma-Aldrich, P5726-1ML) and incubated on ice for 30 minutes. Subsequently, lysates were scraped, transferred to Eppendorf tubes and centrifuged to 1600 x g for 10 minutes at 4^o^C. The resulting supernatants were collected, and total protein concentration was determined using a NanoDrop spectrophotometer (Thermo Fisher Scientific) using the protein measurement function.

Cell lysates were aliquoted and subjected to cold acetone precipitation. Pellets were resuspended in 100mM triethylammonium bicarbonate (TEAB) buffer and digested overnight at 37^o^C using trypsin at a 100:1 protein-to-enzyme ratio. Prior to digestion, samples were reduced with dithiothreitol (DTT) and alkylated with iodoacetamide (IAA). The digested peptides were desalted using C18 spin columns, dried by SpeedVac and stored until mass spectrometry analysis.

***Liquid chromatography-mass spectrometry (LC-MS/MS)***

Tryptic peptides were directly ionized using an EASY-Spray ion source (Thermo Fisher Scientific) and analysed on an Orbitrap Eclipse Tribrid mass spectrometer (Thermo Fisher Scientific) coupled to an Ultimate 3000 RSLC nanoLC system. For chromatographic separation, peptides were first trapped on a Thermo Acclaim Pepmap trap column (2cm x 75µm, 3µm C18 particles), then separated on an EASY-Spray C18 analytical column (50cm x 75 µm, Thermo Fisher Scientific).

Elution was performed using a binary buffer system comprising Buffer A (5% acetonitrile, 0.1% formic acid) and Buffer B (80% acetonitrile, 0.1% formic acid). The gradient was as follows: 4% to 10% B over 5 minutes, 10% to 30% B over the next 32.5 minutes, 30% to 40% B by 40 minutes, 40% to 99% B by 42.5 minutes, maintained at 99% B until 46.9 minutes and re-equilibrated to 4% at 47 minutes.

***Data-independent acquisition (DIA) parameters***

MS data were acquired in positive ion mode using a heated ion transfer tube at 275^o^C. DIA spectra were acquired within Xcalibur 4.7 with the following parameters: scan range 400-900m/z, resolution 60,000 at m/z 200, a normalised AGC target of 250% and automatic maximum injection time. MS/MS spectra were acquired in HCD mode with a 12Da isolation window and 1Da overlap, spanning 400-900 m/z. Fragment scan range was 145-1450 m/z, with a resolution of 15,000, AGC target of 900% automatic injection time and normalised collision energy of 30%. All spectra were collected in centroid mode and positive polarity.

***Data processing and quantification***

DIA raw files were analysed via a pipeline within PEAKS Studio (version 12; Bioinformatics Solutions Inc.) against the UniProt/Swiss-Prot human database. Search parameters included automatic mass error detection, trypsin specificity with one allowed missed cleavage, fixed modification of cysteine carbamidomethylation and dynamic modifications including methionine oxidation and phosphorylation on serine, threonine, or tyrosine. Peptide identification was filtered at a 1% false discovery rate (FDR). Label-free quantification was performed using the embedded DIA LFQ workflow in high precision mode, with default peptide and protein filters and total ion current (TIC) normalisation. Extracted precursor ion intensities were used for downstream differential expression analysis.

***Pathway enrichment analysis***

1. Data preparation and differential expression classification

Proteomic data comparing (i) untreated HN-SCC (control), (ii) HN-SCC exposed to *Fn* supernatant, (iii) HN-SCC exposed to butyrate were imported and analysed using a structured enrichment workflow in R. Protein identifiers were mapped to gene symbols and differential expression analysis was performed.

Proteins with an adjusted P value (padj) < 0.05 were classified as upregulated (log₂FC > 0) or downregulated (log₂FC < 0).

2. Overrepresentation enrichment analysis using clusterProfiler

Overrepresentation analysis was carried out using the clusterProfiler R package (v4.8.2). Reactome gene sets were downloaded from the Molecular Signatures Database (MSigDB v2024.1). The reference sets were filtered to retain only gene sets containing genes detected in the proteomics dataset prior to enrichment analysis.

Enrichment testing was undertaken on the upregulated and downregulated gene sets individually using the enricher( ) function. Results were combined into a single dataset and filtered to retain only pathways meeting two criteria: (i) an adjusted p-value of ≤0.05 and (ii) >5 overlapping genes between the input gene list and the pathway.

Pathways were annotated according to the direction of gene expression change.

3. Pathway filtering and visualisation

To facilitate interpretation, the negative logarithm of the adjusted p-value and the gene ratio were calculated for each enriched pathway.

***Pathway enrichment analysis (TCGA/TCMA data)***

To investigate whether biological processes identified experimentally could also be observed in human tumours, we performed pathway enrichment analysis of tumour gene expression in relation to microbial composition and inferred microbial metabolic potential.

Community phenotype indices (CPIs) for butyrate and propionate biosynthetic potential were calculated using previously described genus-level metabolic phenotypes derived from bacterial genomic reconstruction (Frolova et al.). For each metabolite, genus-specific phenotype indices were weighted by the corresponding relative abundance (RA) and summed across genera represented in the reference database. The resulting values were normalised to the cumulative RA of these genera. Samples in which less than 75% of the microbial RA was represented in the reference database were excluded, yielding 143 patients for analysis. To investigate potential contributions from bacteria other than *Fusobacterium*, a non-*Fusobacterium* butyrate CPI was calculated by subtracting the contribution of *Fusobacterium* from the community-wide butyrate CPI, whilst retaining the original normalisation denominator.

TCGA HNSC RNA sequencing data (Illumina HiSeq; log2(x+1) RSEM-normalised expression values) for primary tumour samples were downloaded from the UCSC cancer genome browser and matched to TCMA microbiome data using patient identifiers. Genes with expression values ≥1 in at least 10% of samples were retained, yielding 18,286 genes for analysis.

Associations between tumour gene expression and *Fusobacterium* RA, butyrate CPI and propionate CPI were investigated separately using linear regression implemented in the limma R package, with empirical Bayes moderation incorporating an expression-dependent variance trend. Predictors were modelled as continuous variables and standardised to unit variance. Associations with the non-*Fusobacterium* butyrate CPI were additionally adjusted for *Fusobacterium* detectability and RA among patients with detectable *Fusobacterium*. The latter was centered at the mean RA among patients with detectable *Fusobacterium* and set to zero in patients with undetectable *Fusobacterium*.

Pathway analysis was performed using preranked gene set enrichment analysis (GSEA) in clusterProfiler. Genes were ranked by the limma moderated t-statistic for each predictor, and enrichment was tested against Reactome gene sets (MSigDB v2024.1), retaining gene sets containing between 10 and 500 represented genes. P values were adjusted using the Benjamini–Hochberg method across all pathways tested within each model. Positive and negative normalised enrichment scores (NES) indicate enrichment of pathways associated with higher and lower values of the respective microbial predictor, respectively. Pathways relevant to the experimental proteomic findings were selected for visualisation, irrespective of the direction or statistical significance of their enrichment in human tumours.

### **Cell irradiation**

***Preparation for cell irradiation with a linear accelerator***

For 2D cell cultures of HNC, cells were irradiated in well plates containing 300μl medium per well, empty wells were filled with 300μl PBS to improve dose uniformity across the plate. Plates were placed on 10mm of Bart’s Solid Water WTE. A representative plate containing 300μl PBS in each well was subject to CT imaging. The resulting CT dataset was imported into a clinical treatment planning system (TPS) configured with the geometric and dosimetric parameters of the clinical linear accelerator. The MU to deliver the prescription dose was calculated using a single applied field in the TPS. To validate the accuracy of the calculated MU settings, dosimetric validation was conducted using calibrated Gafchromic film and thermoluminescent dosimeters (TLDs). These measurements confirmed alignment between the measured dose and the 100% isodose coverage predicted by the TPS at the cell layer position.

For bacterial irradiation alone, 10mL of bacterial suspension (prepared as described in the ‘Preparation of bacterial cultures and supernatant’ section) was transferred into a Falcon tube. This was subsequent to initial inoculation from agar plates into BHI broth. 50 x 10^6^ cells were then transferred into fresh BHI after 24 hours and cultured for a further 18-24 hours prior to irradiation to ensure standardisation. The falcon tube containing the bacterial suspension was laid horizontally, surrounded by water-equivalent bolus material (Superflab; Radiation Products Design Inc., Albertville, MN) and placed on 47mm of Bart’s Solid Water WTE. An additional 3mm layer of WTE was positioned beneath the body of the Falcon tube (excluding the lid) to level the tube and ensure a consistent path length for radiation delivery. A further 6cm of Bart’s Solid Water WTE was placed over the tube to provide appropriate backscatter during posterior beam irradiation. This set-up was subjected to CT imaging.

For epithelial/bacterial co-culture irradiation, a 48-well cell culture plate containing 10 x 105 HNC (TR146) cells in addition to Fn cells (cell number dependent on MOI) with a total volume of 300µl medium in each well was placed on a 10mm slab of Bart’s Solid Water WTE phantom material (St Bartholomew’s Hospital, London, UK), to ensure adequate dose delivery to the base of each well. This set-up was subjected to CT imaging.

The resulting CT dataset was imported into the TPS to model a single static MV field to ensure homogeneous dose coverage across the full length of the bacterial suspension. The number of monitor units (MUs) required to deliver the prescribed dose uniformly was calculated manually and verified independently using the TPS (Supplementary figure S1).

***Cell irradiation with a linear accelerator***

For experimental irradiation, plates were placed on 10mm Bart’s WTE on the treatment couch and centred using the linear accelerator light field crosshairs. The source-to-surface distance (SSD) was set to 100cm using the optical distance indicator.

Falcon tubes containing the bacterial culture suspension were positioned on the treatment couch and their geometric centre was aligned to the linear accelerator isocentre using the room’s external lasers.

Irradiations were delivered using posterior 6 MV photon beams, with a gantry angle of 180o and a field size of 20 x 20cm2. MU settings were applied as calculated to deliver the prescribed dose, using an irradiation set-up designed to achieve homogenous dose delivery to the adherent cell layer or bacterial suspension. Following irradiation of bacterial suspensions, infections of HNC cell lines were carried out immediately post-irradiation. In experiments involving supernatant collection or metabolomics analysis, 5 x 10^6^ cells were transferred into fresh BHI and cultured for 48 hours before the supernatant was filtered and either analysed via NMR or used to inoculate 2D HNC cell cultures. Cell viability of HNC cells co-cultured with either irradiated bacteria or bacterial supernatant was assessed after 3-5 days, using the protocol described in the *‘Cell viability assay’* section.
